# DNA-PK activity is a key regulator for TRF2-Apollo mediated telomere length control

**DOI:** 10.64898/2026.12.15.772390

**Authors:** Shayan Hosseinzadeh, Carter J Simington, Robert Lu, Annika Martin, Stella Tran, Ahrim Jung, Dirk Hockemeyer

## Abstract

The shelterin protein TRF2 is essential for chromosome-end protection and has long been implicated in telomere length regulation, but the mechanisms by which TRF2 controls telomere length remain poorly understood. Using deep mutational scanning in locally haploid human pluripotent stem cells, we genetically separated the essential functions of TRF2 from its role in telomere length regulation. This screen identified mutations of TRF2 F162, which disrupts recruitment of the nuclease Apollo, as a separation-of-function mutation that uncouples TRF2 essentiality from telomere length regulation. Both TRF2 F162 mutations and Apollo loss caused progressive telomere shortening and reduced cellular fitness. However, TRF2 F162A and mutations disrupting the TRF2-binding motif of Apollo each caused more severe fitness defects than loss of Apollo catalytic activity, suggesting that disruption of the TRF2-Apollo interaction is mechanistically distinct from loss of Apollo nuclease activity. F162 mutations did not further compromise fitness in Apollo-deficient cells, demonstrating that the F162-associated defects require Apollo. Surprisingly, DNA-PK inhibition robustly rescued the fitness and telomere-length defects caused by either perturbation. DNA-PK inhibition also suppressed the synthetic lethality caused by combined loss of Apollo and RAP1, allowing these cells to maintain normal telomere length. These findings support a model in which TRF2 not only tethers Apollo to telomeres but also restrains its activity, whereas DNA-PK licenses productive engagement with newly replicated chromosome ends. Together, these findings identify DNA-PK as a critical regulator of human telomere length homeostasis.

## Introduction

Telomeres protect chromosome ends from inappropriate recognition and processing by DNA damage response (DDR) and DNA repair machinery. In mammalian cells, these functions are mediated by shelterin, a six-subunit protein complex that binds telomeric DNA and coordinates chromosome-end protection and telomere repeat addition by the enzyme telomerase(1–5). TRF2, encoded by the *TERF2* gene, is a central component of shelterin that binds double-stranded telomeric repeats and contributes to the recruitment and organization of shelterin at chromosome ends(6–10). TRF2 has a pivotal role in suppressing ATM-DNA damage signaling and end-to-end chromosome fusions(6, 7, 11, 12) and has also been implicated as a negative regulator of telomere length(13). While TRF2 mediated chromosome-end protection has been extensively characterized(3), how TRF2 regulates telomere length remains unclear.

Human population genetics has provided surprisingly little direct insight into the telomere length-regulatory functions of TRF2, as *TERF2* variants have not consistently been reported to be associated with human disease. In contrast, TRF2 recruits or regulates several factors whose disruption causes telomere biology disorders. RTEL1 and Apollo/SNM1B are recruited to telomeres through interactions with TRF2, and pathogenic variants in both genes cause telomere biology disorders(14–20). RTEL1 promotes S-phase t-loop disassembly(21–23) and Apollo processes newly replicated leading-strand telomeres (14, 17, 18, 24–28). TRF2 also recruits factors such as XPF–ERCC1(29–31) and the structure-specific nuclease scaffold SLX4, which promotes telomere trimming the regulated processing of branched telomeric DNA structures and has been implicated in telomere length homeostasis(32–34). Disrupting individual TRF2 interactions therefore provides a potential strategy to separate these length-regulatory functions from the broader requirement for TRF2 in chromosome-end protection and cellular viability.

TRF2 recruits the 5’-exonuclease Apollo through its TRF homology (TRFH) domain to facilitate the processing of newly replicated leading-strand telomeres(19, 35). Leading-strand synthesis initially generates a blunt chromosome end that must be resected to form the 3′-overhang required for telomere protection. Disruption of this interaction through mutation of TRF2 F120 in mice or F162 in humans causes defective leading-end processing, ATM activation, and chromosome-end fusions(35). Apollo-mediated processing is further regulated by DNA-PK, which protects newly replicated leading ends from inappropriate MRN-dependent resection and controls Apollo access to these termini(36–38). Thus, current models place the TRF2-Apollo interaction and DNA-PK at the center of a coordinated pathway that converts newly replicated blunt telomeres into protected chromosome ends.

However, the essential protective functions of TRF2 make it difficult to genetically dissect these interactions without causing profound telomere deprotection. Genetic studies have established that TRF2 is essential in differentiated mammalian cells, where TRF2 loss causes severe telomere deprotection and chromosome-end fusions(6, 8, 11, 12, 39, 40). Intriguingly, recent studies in mouse pluripotent stem cells have challenged the universality of this requirement by demonstrating that TRF2 can be deleted without the extensive telomere loss, DNA damage, and chromosomal instability observed in differentiated cells(41, 42). Whether human pluripotent stem cells similarly tolerate disruption of TRF2, and whether such a system could reveal functions of TRF2 in telomere length regulation that are normally obscured by its essential role in end protection, remains unknown.

Here, we first establish that TRF2 is essential in human pluripotent stem cells (hPSCs) and then perform a systematic sequence-function analysis of human TRF2 to identify separation-of-function variants that alter telomere length while retaining the essential functions required for cell viability. Using hPSCs, we define TRF2 domains and protein interactions that differentially contribute to telomere protection and telomere length homeostasis. We identify TRF2-dependent regulation of Apollo as a determinant of telomere length and uncover an unexpected role for DNA-PK in this pathway. Inhibition of DNA-PK suppresses the telomere length defect caused by Apollo loss, revealing a link between TRF2-dependent telomere end processing, DNA-PK activity, and telomere length maintenance. Together, these findings genetically separate the protective and length-regulatory functions of TRF2 and establish a pathway through which TRF2 coordinates chromosome-end processing with telomere length homeostasis in human stem cells.

## Results

### TRF2 is essential for telomere protection in human pluripotent stem cells

TRF2 is essential for telomere protection and viability in differentiated mammalian cells but can be deleted in mouse embryonic stem cells (mESCs) without substantial telomere deprotection or loss of viability(41, 42). To assess TRF2 essentiality in human pluripotent stem cells (hPSCs), we generated TERF2 locally haploid hPSCs (loHAP) using our previously established approach (43, 44) (Fig. 1A, Fig. S1A). Subsequent CRISPR/Cas9 mutagenesis of the remaining TERF2 allele in exons 3 and 8 encoding key functional domains resulted in rapid depletion of frameshift mutations, whereas frameshift alleles persisted in diploid parental cells (Fig. 1B-D). Accordingly, frameshift clones in exon 3 and 8 could not be clonally isolated from TRF2 loHAPs. In contrast, frameshifts within the N-terminal extension of the long TRF2 isoform were tolerated, consistent with the shorter TRF2 isoform initiating translation at M43 representing the predominant functional protein(45, 46) (Fig. 1C,D). Edited pools of TRF2 loHAPs were plated to monitor allele frequencies and telomeric DNA damage phenotypes over one week. As expected, the depletion of TRF2 frameshift mutations coincided with onset of severe telomere deprotection. Three days after mutagenesis targeting the TIN2-interaction region(19), inhibitor of DNA damage (iDDR) region(12), or the MYB domain, up to 38% of bulk edited cells exhibited more than five telomere dysfunction-induced foci (TIFs)(40), marked by the colocalization of γH2AX or 53BP1 with telomeres (Fig. S1B–F). Change in the TIF burden over time corresponded with decline in the frameshift allele frequency and was specifically associated with telomeres lacking detectable TRF2 signal (Fig. S1G). Thus, unlike mESCs, hPSCs require TRF2 for telomere protection and viability.

**Fig. 1.**
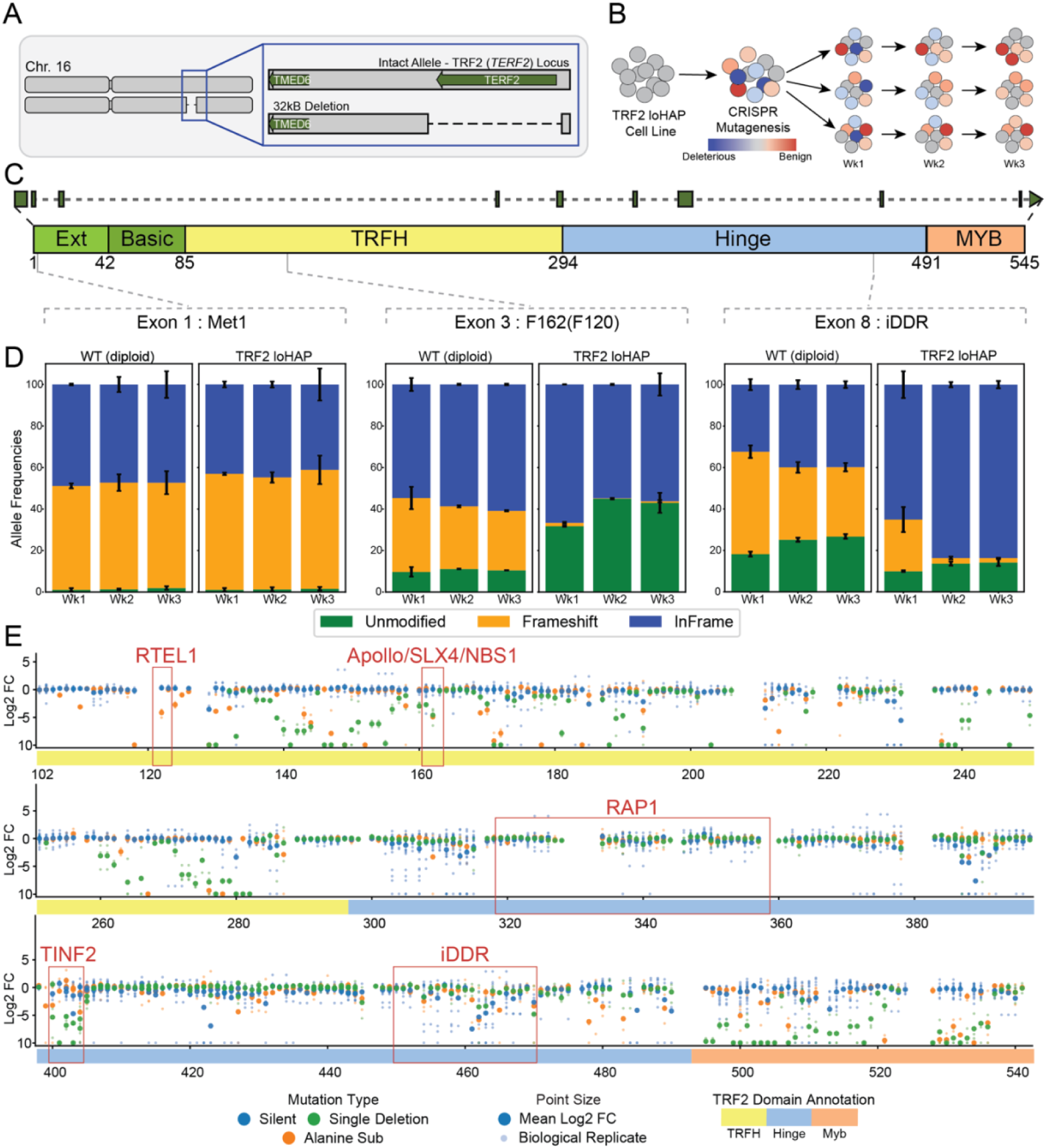
TRF2 is essential for telomere protection in human pluripotent stem cells. (A) Schematic of TRF2 loHAP generation, deleting a 32kB region of the TERF2 locus on chr. 16, including the promoter. (B) Schematic of CRISPR screening paradigm. NHEJ or HDR-mediated mutagenesis of the remaining TERF2 allele results in a spectrum of mutations with a direct genotype to phenotype correlation. (C) Schematic of TERF2 locus and TRF2 functional domains. Ext = N-terminal extended isoform. TRFH = telomere repeat factor homology domain, MYB = MYB/SANT DNA binding domain. (D) NHEJ essentiality screens in parental wildtype diploid and TRF2 loHAP at M1 of the N-terminally expended isoform (exon 1), F162 (F120) residue in the TRFH domain (exon 3), and the iDDR in the Hinge domain (exon 7). Mean of three biological replicates are shown, with error bars representing the standard error of the mean. (E) Summary dot plot of the week 3 log2 fold change for all silent mutations, alanine substitutions, and single-codon deletions generated within the deep mutational scan screen in TRF2 loHAP from the TRFH domain to the Myb domain (AA102-542). Large dots indicate mean values at a given amino acid position, and smaller dots show individual biological replicates. The silent mutation mean for a given position is represented by the mean of all silent alleles carrying a codon change at that position. Boxed in red are reported TRF2 protein interaction domains.

The rapid depletion of loss-of-function alleles provides a quantitative readout for systematic analysis of TRF2 sequence requirements. Using single-stranded oligonucleotide pools as homology-directed repair (HDR) templates to perform deep mutational scanning (DMS) in the TRF2 loHAPs, we introduced alanine substitutions, single amino acid deletions, silent mutations, and selected ClinVar(47) and gnomAD(48) variants of uncertain significance (VUS) across the TRF2 coding sequence (Table S1-3). Allele depletion was evaluated by the log2 fold change of three independent biological replicates from week 1 to week 3 (Data S1). This provided functional measurements for 85% (463/542) of amino acid positions, with alanine substitutions generated at 75% (365/487) of non-alanine residues and single deletions generated at 59% (318/542) of residues (Fig. 1E, Fig. S2A, Data S1). Strongly depleted variants clustered within the TRFH domain and the C-terminal MYB domain, the TIN2-interaction interface, and protein-interaction interfaces with Apollo/SLX4/NBS1 (F162)(19, 34, 49). In contrast, mutations affecting the TRF2-RAP1 interaction were largely tolerated, consistent with previous studies in human cells(50) (Fig. 2E).

**Fig. 2.**
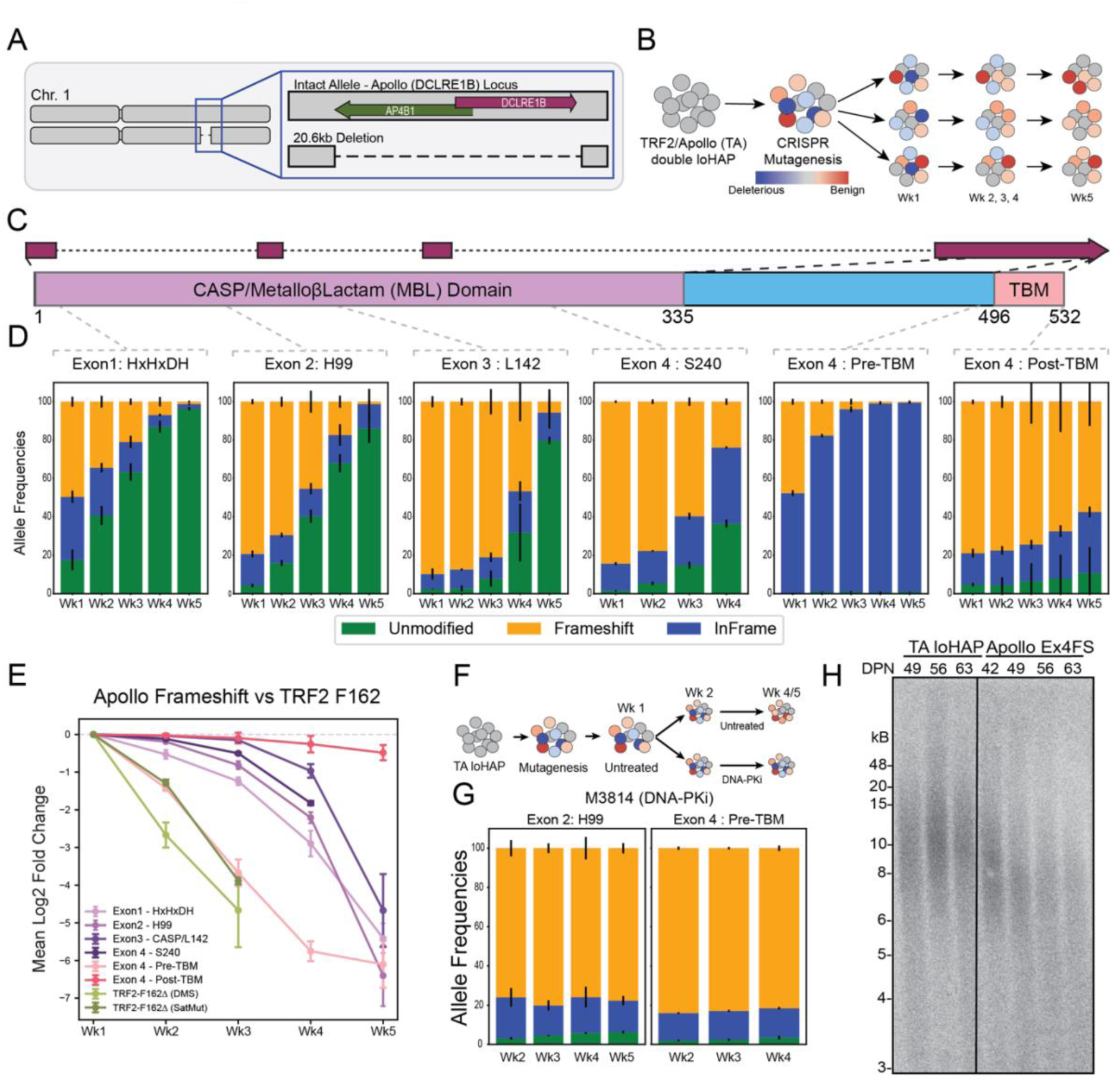
DNA-PK inhibition rescues the fitness defect caused by Apollo loss. (A) Schematic of TRF2/Apollo (TA) double loHAP generation, deleting a 20.6kB region of the Apollo locus on chr. 1 in the parental TRF2 loHAP. (B) Schematic of CRISPR screening paradigm on the remaining Apollo locus. (C) Schematic of Apollo locus and Apollo/SNM1b functional domains. TBM = TRF2 binding motif. (D) NHEJ essentiality screens in TA loHAP at reported functional domains in every exon of DCLRE1b. Mean of three biological replicates are shown, with error bars representing the standard error of the mean. (E) Comparison of mean log2 change in allele frequency versus week 1 for frameshift alleles from NHEJ essentiality screens in (D) and TRF2-F162Δ alleles from screens in Fig. 1E and Fig. S7A. (F) Schematic of CRISPR screening paradigm to evaluate effect of DNA-PK inhibition on allele spectrums. (G) NHEJ essentiality screens in TA loHAP in exon 2 and exon 4 were split at week 2 into M3814 (DNA-PK inhibitor) arms. (H) Telomere restriction fragment (TRF) Southern blot analysis of telomere length over 3 weeks in parental TA loHAP compared to a frameshift clone in exon 4 upstream of the TBM generated in the TA loHAP.

TRF2 homodimerization is mediated by its highly structured TRFH, which contains nine ɑ-helices (Fig. S2B). Analysis of mutations in the TRFH domain indicated greater intolerance for single-codon deletions than missense mutations (Fig. S2C). Alanine substitutions were observed at approximately 85% of positions within the TRFH that a silent mutation was generated, but only 59% of single-codon deletions were observed at week 1 in all three biological replicates at these same positions. To distinguish whether this was due to an intolerance to structural perturbation of the TRFH or a lack of efficient generation of deletions in these exons, we re-targeted helix 4 of exon 6 and helix 5 of exon 7 in TRF2 loHAP and parental diploid cells (Fig. S2C). Frameshift mutations generated in the loHAP depleted rapidly as expected (Fig. S2D, G). Interestingly, while single amino acid and larger in-frame deletions were generated and persisted in the parental diploid, these mutations were observed at a substantially lower frequency at the first timepoint and were completely depleted within two weeks (Fig. S2E,F,H,I). Thus, mutations altering the positioning of the ɑ-helices involved in TRF2 dimerization were equivalent to complete loss-of-function.

Our DMS also identified several VUS within the linker region immediately N-terminal to the MYB domain that showed strong depletion, indicating functional constraints outside the major structured domains. Many of these variants mapped to the largely unstructured Hinge domain at residues with no previously characterized function. To assess whether these functional constraints were captured by computational predictions, we compared our DMS results with AlphaMissense pathogenicity scores(51). Although AlphaMissense assigned high pathogenicity scores to many strongly depleted missense variants, several variants within the Hinge domain that caused pronounced fitness defects were classified as likely benign (Fig. S2J). These findings highlight the ability of experimental functional screens to identify functionally important residues in poorly characterized regions of TRF2 that are not readily recognized by computational pathogenicity predictions.

Because TRF2 loss is incompatible with long-term hPSC viability, we reasoned that mutations that did not compromise cell viability could nominate candidate separation-of-function alleles affecting TRF2-dependent telomere length regulation. Guided by the functions of TRF2 implicated in telomere maintenance, we therefore first examined tolerated mutations in domains and interaction surfaces previously linked to telomere processing and length control.

### Disruption of the TRF2 Basic domain or RTEL1 recruitment does not alter telomere maintenance in stem cells or stem cell derived fibroblasts

DMS across residues D51-Y102 largely failed to generate HDR-derived targeted mutations, likely because of the repetitive sequence in this region (Fig. S3A). Instead, we observed large in-frame deletions spanning much of the canonical TRF2 Basic domain (M43–A85), which has been implicated in t-loop stabilization and protection from excessive telomere processing(21, 46, 52–55). These deletions persisted throughout the screen without a notable effect on cellular viability (Fig. S3B-D). To directly test the essentiality of the Basic domain, we isolated clones carrying endogenous disruptions of this region (Fig. S4A–C). Independent clones either lacked most of the Basic domain (ΔBasic-#1 and ΔBasic-#2) or carried dual frameshift mutations across the Basic domain that encoded an alternative amino acid sequence before restoration of the native TRF2 reading frame downstream (Scramble-#1, Fig. S4C). These mutants showed no increase in γH2AX TIFs and maintained stable telomere length over approximately 70 days of hPSCs culture (Fig. S4D,E). Moreover, cells lacking the Basic domain proliferated normally for >75 days after differentiation into fibroblast-like cells. Thus, the TRF2 Basic domain is dispensable for telomere protection and length maintenance in hPSCs and hPSC-derived fibroblasts when TRF2 lacking this domain is expressed from its endogenous locus.

The absence of a telomere-length phenotype following disruption of the Basic domain prompted us to examine other TRF2 functions controlling t-loop dynamics. TRF2 recruits the helicase RTEL1 during S phase to promote t-loop disassembly and prevent inappropriate SLX4-dependent t-loop excision and telomere loss(23, 56). RTEL1 recruitment has been mapped to interact with I121 within helix 2 of the TRFH domain and proposed to be regulated by phosphorylation of TRF2 S365(57). Saturation mutagenesis of I121 and the adjacent I124 residue, which are spatially stacked above one another in the ɑ-helix, revealed depletion of multiple substitutions at both positions, with partial rescue by ATM inhibition (Fig. S5A–F), whereas substitutions at S365, including S365A, were well tolerated (Fig. S5G). To determine whether the fitness defects at I121 reflected impaired RTEL1-dependent telomere maintenance, we isolated an endogenous TRF2 I121A clone and compared it with heterozygous and homozygous *RTEL1* frameshift mutants. RTEL1 mutants showed progressive telomere shortening, while TRF2 I121A cells maintained stable telomere length (Fig. S5H). Thus, although substitutions at the reported RTEL1-interaction site can impair cellular fitness, they do not phenocopy RTEL1 loss with respect to telomere length maintenance.

### Disruption of the TRF2–Apollo interaction is more deleterious than loss of Apollo catalytic activity

Partial loss-of-function mutations identified in the TRF2 screen were F162A and F162 deletion (F162Δ), which forms a shared docking site for several telomere-associated factors, including Apollo/SNM1B, SLX4, and NBS1(19, 34, 49) (Fig. 1E). Thus, depletion of F162 mutants could be driven by loss of one or several TRF2-dependent interactions. Apollo, encoded by DCLRE1B, was of particular interest because its recruitment to TRF2 through a C-terminal TRF2-binding motif contributes to telomere length maintenance, and disruption of this interaction has been linked to telomere biology disorders(14, 17, 19, 58).

We therefore asked whether loss of Apollo could account for the fitness phenotype associated with mutating of the F162 residue. To define Apollo requirements in hPSCs, one copy of the DCLRE1B gene was deleted to generate an Apollo loHAP in the TRF2 loHAP background (TA loHAP, Fig. 2A, S6A). Mutagenesis of the Apollo metallo-β-lactamase (MBL) and β-CASP catalytic domains resulted in gradual depletion of loss-of-function alleles, with frameshift mutations persisting for over three weeks before exhibiting strong negative selection (Fig. 2B-D). In-frame deletions that disrupted the conserved HxHxDH catalytic motif in the MBL produced similar viability defects as frameshift alleles (Fig. S6C), consistent with loss of Apollo MBL-nuclease activity being equivalent to full loss of Apollo(35). Consistent with this observation, the combined frequency of frameshift and in-frame indels in the parental diploid cells (TRF2 loHAP) declined to approximately 27% by week 5, which is what we would predict given the week 1 allele frequencies (Fig. S6B). Similar kinetics for frameshift mutations generated throughout the gene body were observed (Fig. 2D). Thus, unlike mutations at TRF2 F162, complete loss of Apollo function did not cause rapid negative selection.

In contrast, mutations disrupting the C-terminal TRF2-binding region of Apollo, encoded by a conserved YxLxP motif(19), showed markedly faster depletion. Frameshift alleles generated immediately upstream of this TRF2-binding motif (TBM), as well as in-frame deletions that ablated this motif, were rapidly selected against, whereas mutations introduced downstream of this motif were largely tolerated (Fig. 2D; Fig. S6D). These distinct selection kinetics indicate that disruption of the TRF2–Apollo interaction is more deleterious than loss of Apollo catalytic activity alone (Fig. 2E) and suggest that the strong fitness defect associated with TRF2 F162 cannot be explained simply by loss of Apollo nuclease function. This is consistent with previous reports of a severe case of Hoyeraal-Hreidarsson in which a truncated Apollo protein (Apollo-Δ) was proposed to act as a dominant negative allele(17). Indeed, a TA loHAP clone with a frameshift deletion upstream of the TBM exhibited gradual telomere shortening despite active telomerase (Fig. 2H). Together, these findings suggest that TRF2 not only recruits Apollo to telomeres but also restricts its activity.

### DNA-PK inhibition rescues the fitness defect caused by Apollo loss

DNA-PK inhibition has been reported to phenocopy defects in Apollo-dependent telomere processing(36); we therefore hypothesized that DNA-PK inhibition could exacerbate the loss of Apollo function. Mutagenized pools targeting Apollo exons 1, 2, and 4 were split at week one and cultured with DNA-PK inhibitors for up to five weeks (M3814, 1µM or NU7026, 10µM, Fig. 2F). Unexpectedly, the frequency of loss-of-function alleles in Apollo exons 1, 2, and 4 remained stable over the duration of the screens when cells were treated with DNA-PK inhibitors, suggesting that inhibition of DNA-PK rescues Apollo loss-of-function (Fig. 2G; Fig. S6E). These results indicate that, rather than acting in parallel with Apollo, DNA-PK activity contributes to the fitness defect that emerges following Apollo loss.

### The fitness defect caused by TRF2 F162 mutations requires Apollo and DNA-PK activity

The unexpected rescue of Apollo loss by DNA-PK inhibition raised the possibility that DNA-PK activity and TRF2-mediated Apollo recruitment function in the same pathway. We therefore returned to TRF2 F162 and tested genetically whether the fitness defect caused by disruption of this interaction surface depended on Apollo and DNA-PK activity. Saturation mutagenesis of F162 confirmed strong sequence constraint at this position, with only biochemically similar substitutions being tolerated (Fig. S7A).

F162 was mutagenized in TRF2 loHAP, TA loHAP, and two independent Apollo-frameshift (Apollo Ex1FS and Ex3FS) cell lines under DNA-PKi. Edited pools of cells were then split into DNA-PKi (M3814, 1µM) maintenance and withdrawal conditions after week 1 (Fig. 3A). Alanine substitutions and deletions affecting F162 were strongly depleted in parental loHAP cells but were rescued in both Apollo frameshift backgrounds (Fig. 3B). Thus, F162 mutations do not phenocopy Apollo loss and are only deleterious in an Apollo-proficient background. Together, this suggests that the primary role of residue F162 is to appropriately regulate Apollo.

**Fig. 3.**
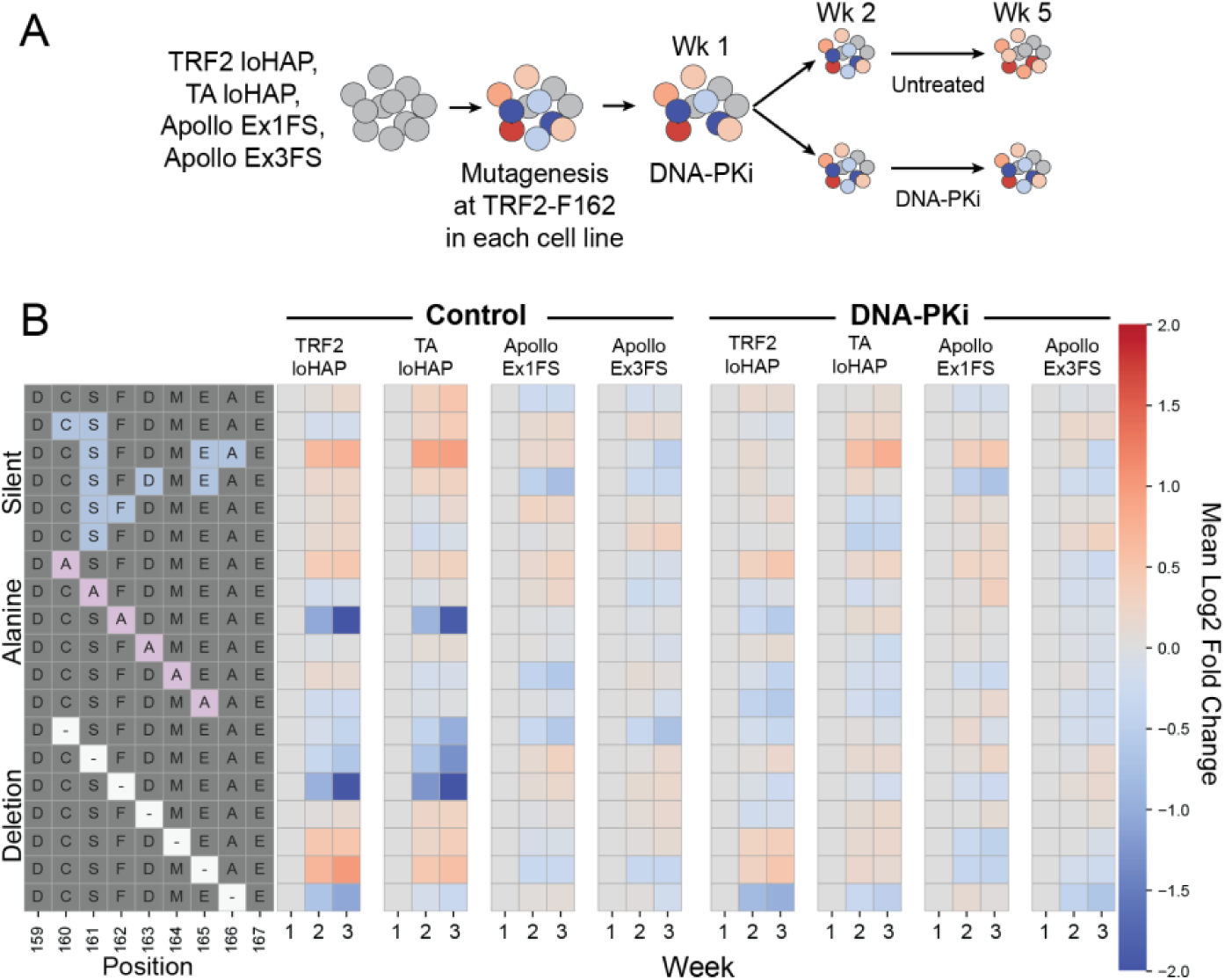
The fitness defect caused by TRF2 F162 mutations requires Apollo and DNA-PK activity. (A) Schematic of DMS screening paradigm at TRF2 F162 residue in TRF2 and TA double loHAPs, and two frameshift clones in Apollo exon 1 and 3 in TA loHAP background. Mutagenesis was followed by immediate DNA-PKi treatment (M3814) and replicates were split into control media or DNA-PKi media arms at week 2. (B) Heatmap showing mean log2 fold change of three biological replicates of indicated targeted HDR mutations through TRF2 F162 (exon 3) across three weeks +/-DNA-PKi for cell lines indicated in (A). Per replicate fold changes are relative to the week 1 DNA-PKi treated-arm allele frequencies for a given replicate and cell line.

DNA-PK inhibition similarly rescued F162 mutations in parental loHAP cells (Fig. 3B; Fig. S7B), whereas no additional effect was observed in Apollo-frameshift cells. In contrast, ATM inhibition did not rescue F162 mutations (Fig. S7C). These genetic and pharmacologic interactions place Apollo and DNA-PK activity in the same pathway underlying the F162-dependent fitness defect. Importantly, DNA-PKi did not compensate for the complete loss of TRF2, as frameshift alleles still rapidly depleted in the presence of DNA-PKi (Fig. S7D), demonstrating that the rescue is specific to disruption of the F162 interaction surface rather than rescue of TRF2 essentiality. Parental wildtype loHAP cells showed no growth defect under DNA-PK inhibition whereas clonal F162 mutant and Apollo-frameshift cell lines exhibited growth defects after DNA-PKi withdrawal, suggesting that rescue by DNA-PKi cannot be explained by reduced proliferation of wildtype cells (Fig. S6F-I, S7E-G). Together, these results reveal that the fitness defect caused by disruption of TRF2 F162 is Apollo and DNA-PK dependent.

### DNA-PK inhibition rescues Apollo/RAP1 synthetic lethality

RAP1 has recently been shown to cooperate with Apollo to protect telomeres from canonical non-homologous end joining (cNHEJ)(59). Apollo promotes formation of the 3′ overhang at newly replicated leading-strand telomeres, while RAP1 inhibits DNA-PK-dependent recruitment of LIG4, and the combined loss of Apollo and RAP1 results in extensive telomere fusions. We therefore asked whether loss of RAP1 would affect the severity of the phenotype caused by Apollo disruption in hPSCs.

We generated two independent RAP1 frameshift (RAP1FS) clones at the locus responsible for TRF2 interaction(60) in the TRF2/Apollo loHAP background and repeated mutational screens targeting Apollo (Fig. 4A, S8A, B). Consistent with the reported regulatory interplay between RAP1 and Apollo(37, 38, 59), Apollo loss-of-function alleles were more strongly depleted in RAP1 frameshift cells than in RAP1-proficient cells. Exon 1 frameshift alleles were approximately nine-fold less frequent at week 1 and were completely depleted by week 2 (Fig. 4A; Fig. S8B). Deletions disrupting the HxHxDH catalytic motif in the MBL and mutations disrupting the TRF2-binding YxLxP motif were similarly not tolerated (Fig. S8C,D). Thus, in the absence of RAP1, both Apollo nuclease activity and its recruitment by TRF2 are essential for cell viability.

**Fig. 4.**
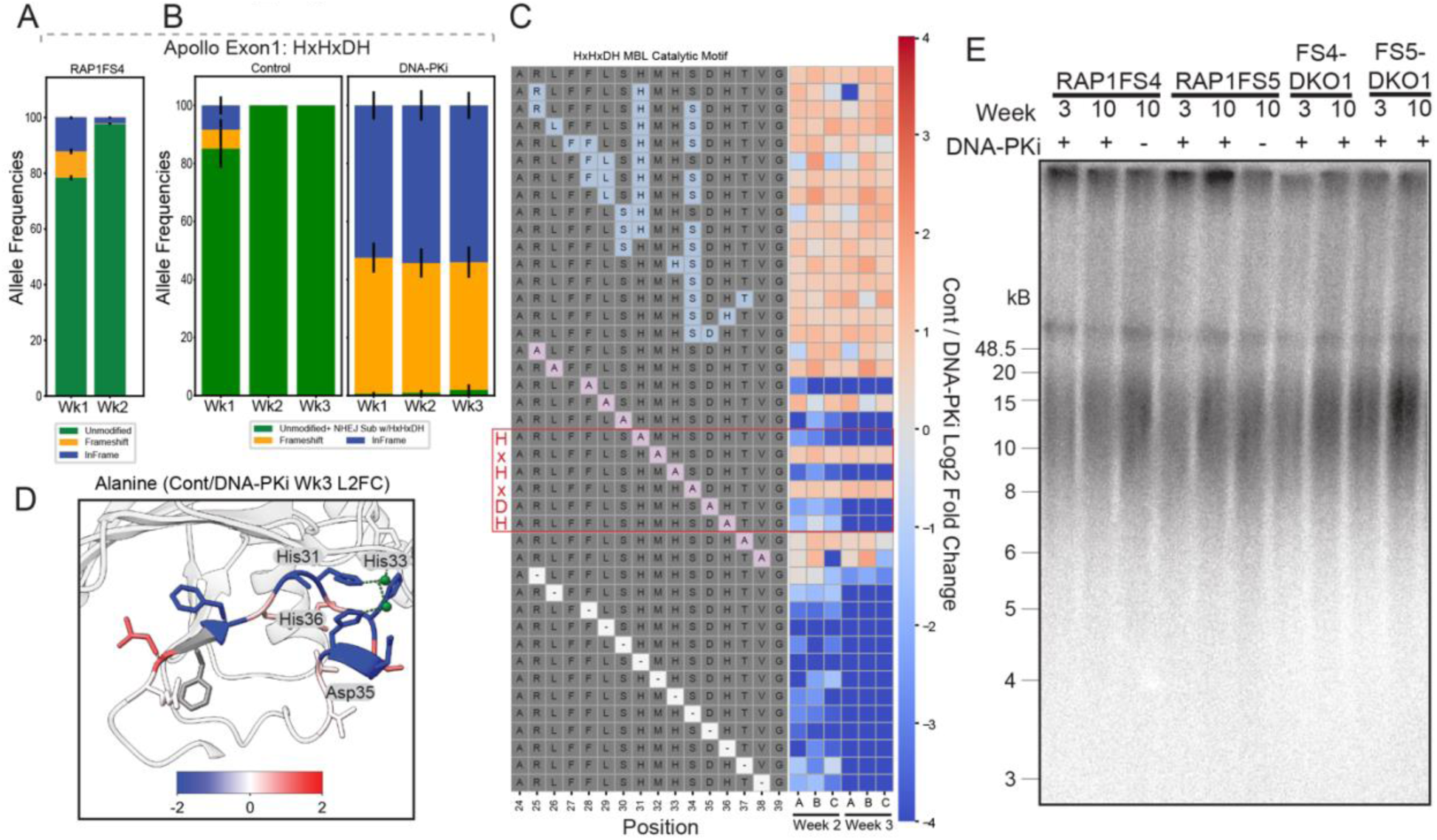
DNA-PK inhibition rescues Apollo/RAP1 synthetic lethality. (A) NHEJ essentiality screen in a RAP1 frameshift (RAP1FS) clone generated in the TA loHAP at the HxHxDH catalytic site (exon 1) of Apollo. Mean of three biological replicates are shown, with error bars representing the standard error of the mean. (B) NHEJ essentiality screen in a RAP1FS4 clone +/-DNA-PKi (M3814). Alleles were translated and categorized into mutation types, with NHEJ substitutions containing an HxHxDH motif considered jointly with unmodified alleles and allele frequencies were relative to the total number of translated reads per replicate. (C) Heatmap showing log2 fold change between control versus DNA-PKi arms of indicated targeted HDR mutations through the HxHxDH site (boxed in red) for three biological replicates across three weeks. (D) Close view of zinc-coordination by Apollo HxHxDH catalytic site colored by the mean week 3 log2 fold change values of alanine substitutions from (C). Model derived from PDB: 5AHO(71). (E) TRF analysis of telomere length over 10 weeks in two parental RAP1FS clones compared to Apollo double knockout (DKO) clones generated by frameshift mutations at the HxHxDH site. Weeks in culture with or without DNA-PKi as indicated.

Because DNA-PK inhibition rescued the progressive fitness defect caused by Apollo loss in RAP1-proficient cells, we next tested whether it could also suppress Apollo/RAP1 synthetic lethality. We mutagenized Apollo exon 1 in RAP1FS cells and cultured under DNA-PKi (M3814, 1µM) or untreated control media. Apollo loss-of-function alleles generated in RAP1FS cells were rapidly depleted in control conditions but persisted in the DNA-PKi treated cells (Fig. 4B). Consistent with the requirement for Apollo catalytic activity in the absence of RAP1, the in-frame alleles that survived in the control condition preserved the HxHxDH motif. Thus, DNA-PK inhibition bypasses the requirement for Apollo in RAP1-frameshift cells.

To define this requirement at amino-acid resolution, we performed DMS across the Apollo HxHxDH motif and compared allele persistence in the presence or absence of DNA-PKi (Fig. 4C). Alanine substitutions of the zinc-coordinating residues, as well as deletions that disrupted the position of the catalytic motif, were strongly depleted without DNA-PK inhibition (Fig. 4C,D). Together, these results demonstrate that Apollo’s nuclease activity is required for viability in RAP1-frameshift cells and that this requirement depends on DNA-PK activity.

The rescue of Apollo/RAP1 synthetic lethality by DNA-PK inhibition allowed us to isolate four Apollo/RAP1 double-knockout (DKO) clones (Fig. S11A). These clones remained dependent on DNA-PK inhibition for long-term proliferation, with cells dying within one week of DNA-PKi withdrawal (Fig. S9A). Alternative DNA-PK inhibitors similarly supported DKO viability, whereas small molecule inhibitors of LIG4, Polθ, ATM and ATR did not, although effective target inhibition could not be independently confirmed for each compound (Fig. S9A, B).

Next, we asked how simultaneous loss of Apollo and RAP1 affects telomere length when cell viability is maintained by DNA-PK inhibition. RAP1FS cells maintained a stable telomere length during long-term culture with or without DNA-PK inhibition. Remarkably, Apollo/RAP1 DKO clones also maintained a stable telomere length during prolonged culture under DNA-PK inhibition (Fig. 4E). However, DKO cells were not viable after DNA-PKi withdrawal regardless of duration in culture under DNA-PKi. Short-term withdrawal of DNA-PK inhibition for one week did not cause detectable acute telomere shortening in DKO cells prior to the cells arresting or dying (Fig. S10). Thus, DNA-PK inhibition permits long-term telomere length maintenance in cells lacking both Apollo-dependent leading-strand processing and RAP1-mediated suppression of cNHEJ.

### DNA-PK inhibition suppresses telomere deprotection and shortening caused by disruption of the TRF2-Apollo pathway

DNA-PK inhibition rescued the fitness defects caused by Apollo loss, disruption of TRF2 F162, and the synthetic lethality of Apollo and RAP1. We next asked whether DNA-PK inhibition also affected telomere protection and length maintenance in cells with TRF2 F162 or Apollo mutations. To test this, we simultaneously generated and isolated independent TRF2 F162 and Apollo mutant clones, as well as clones that remained wildtype during the editing process (eWT) and silent mutant controls, under DNA-PKi. These cells were cultured long term in the presence or absence of DNA-PKi and cryopreserved add different points during the time course (Fig. 5A, Fig. S11B-E).

**Fig. 5.**
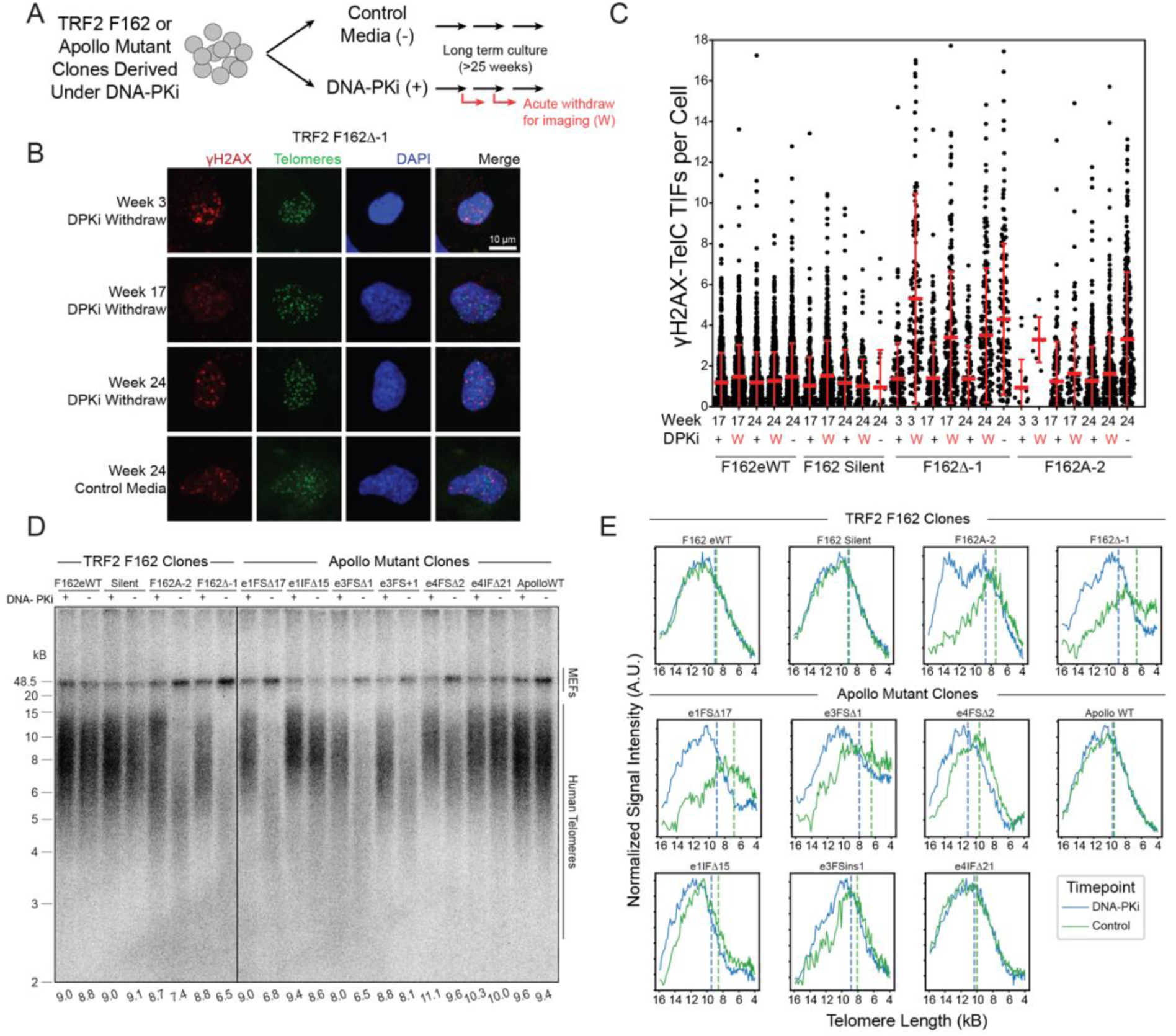
DNA-PK inhibition suppresses telomere deprotection and shortening caused by disruption of the TRF2-Apollo pathway. (A) Schematic of long-term clone cell culture +/-DNA-PKi and acute DNA-PKi withdrawal. Cells were cryopreserved at different passage numbers during the time course and thawed for inhibitor withdrawal and imaging. (B) Representative fluorescence microscopy images of TIF+ F162Δ cells from early, mid, and late passage numbers after acute withdrawal from DNA-PKi for two days, or constitutively culture on control media. Cells were immunolabeled for γH2AX (red) and in situ hybridization of telomeric DNA using TelC PNA probes (green). Scale bar, 10 µm. (C) Quantification of γH2AX-TelC TIFs for an edited WT (eWT), an F162 silent mutation control clone, and two F162 mutant clones. Week indicates weeks in culture +/-DNA-PKi treatment. W indicates two days of acute withdrawal from DNA-PKi at a given passage. (D) TRF analysis of telomere length after 14 continuous weeks +/-DNA-PKi treatment in two F162 control clones, two F162 mutant clones, as well as six Apollo mutant clones and an Apollo wildtype control subclone, all derived in the TA loHAP. MEFs indicate gDNA carryover from MEFs during hPSC isolation. Below each lane is the quantified mean telomere length. (E) Normalized TRF signal intensity as a function of size for lanes in (C). The dashed line indicates the calculated mean telomere length per genotype and treatment at week 14.

Mutant and control clones were cultured with and without DNA-PK inhibition for >24 weeks and analyzed for TIFs by γH2AX immunofluorescence and fluorescence in-situ hybridization (FISH) of telomeric DNA after culture with and without DNA-PKi, and after acute withdrawal of DNA-PKi at different time points at assess any time dependence of telomeric phenotypes (Fig. 5A-C; Fig. S12). Acute withdrawal of DNA-PKi from mutant clones at all timepoints, as well as constitutive culture without DNA-PKi, induced mild TIFs in TRF2 F162 and Apollo mutant cells, while mutants maintained continuously without DNA-PKi showed persistent telomere dysfunction.

Next, we asked what effect DNA-PK inhibition had on these mutants with respect to telomere length homeostasis. Following DNA-PK inhibitor withdrawal, all TRF2 F162 and Apollo frameshift clones showed progressive telomere shortening by TRF, whereas wildtype and silent-mutant control clones maintained stable telomere lengths regardless of treatment (Fig. 5D, E). TRF2 F162A and F162Δ clones exhibited the most rapid and pronounced shortening defect, with a reduction in mean telomere length of ∼2-3.5kB after 16 weeks which was prevented by continuous DNA-PK inhibition (Fig. S13A, B, E, F). Concordant with this telomere loss detected by TRF analysis, TRF2 F162 mutant and Apollo frameshift clones cultured without DNA-Pki displayed reduced telomeric FISH signal at late passage numbers (Fig. S12A,B).

Apollo mutant clones similarly showed progressive telomere shortening after DNA-PK inhibitor withdrawal (Fig. 5D, E; Fig. S13C, D, G, H). In contrast, an exon 4 in-frame deletion that retained the TRF2-binding motif maintained stable telomere length, whereas an exon 1 in-frame deletion disrupting most of the HxHxDH catalytic motif produced a milder shortening phenotype. Thus, disruption of either Apollo catalytic activity or its regulation by TRF2 compromises telomere length maintenance, and these defects are suppressed by DNA-PK inhibition. Together, these results demonstrate that endogenous disruption of TRF2 F162 causes progressive telomere shortening and deprotection, similar to Apollo loss, and that both defects are suppressed by DNA-PK inhibition, identifying DNA-PK activity as a critical determinant of telomere maintenance when the TRF2–Apollo pathway is disrupted.

## Discussion

TRF2 is essential for chromosome-end protection and has long been implicated in telomere length regulation(13, 61), but these functions have been difficult to separate genetically. Here, endogenous disruption of the TRF2 F162 interaction surface caused progressive telomere shortening and reduced cellular fitness, both of which were suppressed by DNA-PK inhibition. Our screen data shows that impaired cellular viability following TRF2 F162 disruption is dependent on Apollo, since mutagenesis of F162 in an Apollo-deficient background is permissive, suggesting that the primary function of F162 is to regulate Apollo. Together with the distinct consequences of disrupting Apollo catalytic activity versus its TRF2-binding region, these findings identify regulation of Apollo as an important mechanism through which TRF2 controls human telomere length and reveal a regulatory network between TRF2, Apollo, and DNA-PK that extends beyond simple recruitment of Apollo to telomeres.

### TRF2 regulates Apollo beyond telomere recruitment

Apollo/SNM1B localizes to telomeres through a C-terminal TRF2-binding motif that interacts directly with TRF2 F162, and loss of Apollo preferentially compromises newly replicated leading-strand telomeres(18, 19, 35). DNA-PK kinase activity and direct interaction between DNA-PK and Apollo are also required for Apollo-dependent leading-end processing, despite being dispensable for bulk Apollo localization to telomeres(36). These observations support a model in which TRF2 tethers Apollo at telomeres while DNA-PK controls its access to the newly replicated chromosome terminus. Earlier observations suggested that TRF2 binding might additionally regulate Apollo activity(35). Specifically, TRF2 binding stabilizes Apollo, whereas ablation of the TRF2-Apollo interaction was associated with reduced colony formation and cell death, leading to the proposal that TRF2-dependent sequestration could protect cells from unregulated Apollo activity(28). Similarly, a disease-associated Apollo-Δ allele lacking the C-terminal TRF2-binding motif behaves as a dominant-negative allele rather than simply phenocopying Apollo deficiency(17). Thus, previous biochemical and genetic observations are compatible with our findings that TRF2 localizes and regulates the engagement of Apollo with telomeres.

Our genetic data provide evidence to refine this model. If disruption of the TRF2-Apollo interaction primarily prevents Apollo recruitment, mutations affecting TRF2 F162 are expected to phenocopy Apollo loss. Instead, F162 mutations produce a substantially stronger fitness defect, and this defect was suppressed by removal of Apollo. Disrupting the interaction from the Apollo side produced a similar distinction: mutations affecting the Apollo TRF2-binding region were more deleterious than loss of Apollo catalytic activity. Moreover, DNA-PK inhibition suppressed the F162 phenotype. These observations are best reconciled with a model in which TRF2-bound Apollo represents a tethered and restrained state, whereas DNA-PK licenses productive engagement of Apollo with the newly replicated chromosome terminus (Fig. 6A). Disruption of the TRF2 F162-Apollo TBM interaction could therefore uncouple Apollo from TRF2-dependent regulation while leaving its catalytic activity and DNA-PK-dependent end engagement intact. The resulting abnormal state requires both Apollo and DNA-PK, explaining why either Apollo loss or DNA-PK inhibition suppresses the F162 fitness defect. A paralogous regulatory strategy operates for the β-CASP nuclease Artemis, whose nuclease activity is constrained by autoinhibition while DNA-PKcs autophosphorylation controls productive engagement with DNA ends(62–64). Although the molecular basis of Apollo regulation is likely distinct, this provides a precedent for coupling restraint of a potentially deleterious nuclease with DNA-PK-dependent access to its DNA substrate. The precise defect could involve altered timing, substrate selection, extent, or termination of Apollo-dependent processing and will require direct analysis of Apollo engagement and chromosome-end structure.

**Fig. 6.**
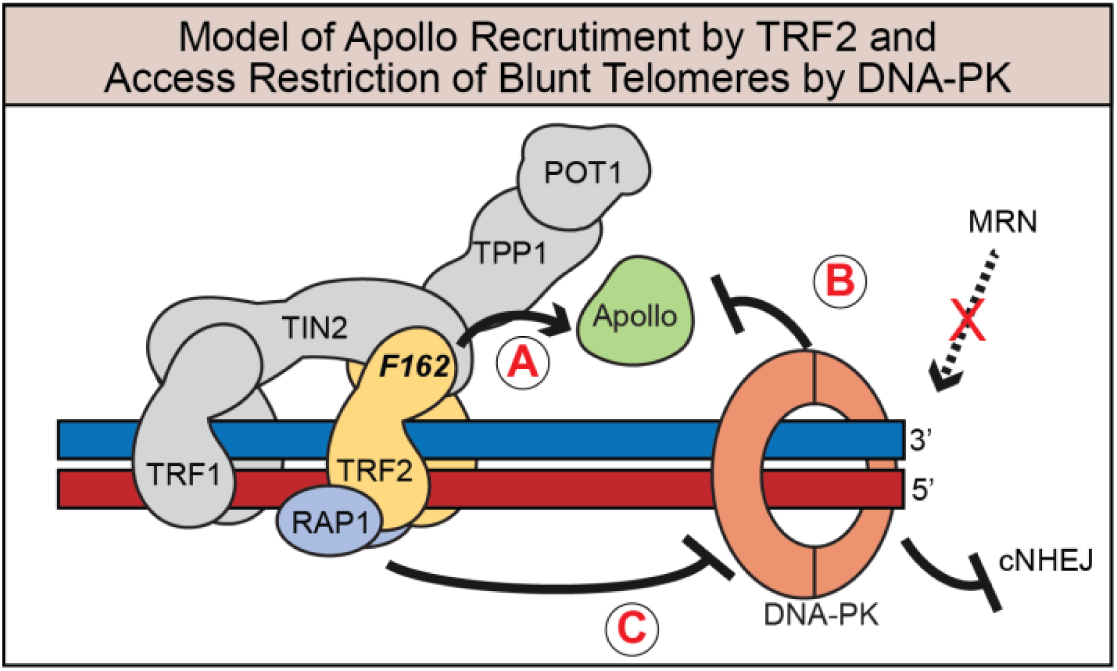
Model of DNA-PK regulation of TRF2-Apollo mediated telomere processing. (A) TRF2 F162 engages and localizes Apollo to chromosome ends of blunt leading strands. (B) DNA-PK sits on newly replicated ends to restrict aberrant telomere processing and license productive engagement by Apollo. (C) TRF2 localization of RAP1 restricts cNHEJ activities of DNA-PK by blocking engagement with LIG4, keeping DNA-PK in a protective state on telomere ends vulnerable to fusions.

### DNA-PK determines chromosome-end fate when Apollo-dependent processing is disrupted

The rescue of Apollo loss by DNA-PK inhibition indicates that DNA-PK has a broader role than simply licensing Apollo activity. DNA-PK inhibition suppressed both the progressive fitness defect and telomere shortening caused by Apollo loss, where inappropriate Apollo activity cannot account for the phenotype. DNA-PK therefore becomes critically important under at least two distinct conditions in which normal leading-end processing is disrupted: when Apollo is absent and when Apollo is present but uncoupled from TRF2. This is consistent with previously established work(36–38, 59, 65, 66) showing DNA-PK activity as a determinant of pathway choice at newly replicated chromosome ends (Fig. 6B). DNA-PK and the TRF2 iDDR suppress alternative MRN-dependent processing of blunt leading-end telomeres, and removal of DNA-PK can permit MRN-dependent processing in Apollo-deficient cells(37). DNA-PK inhibition may therefore alter the processing environment sufficiently to allow an alternative pathway to generate or maintain a functional chromosome end. The identity of this pathway remains unknown, and kinase inhibition may not be equivalent to loss of DNA-PKcs or Ku70/80.

### Parallel control by RAP1 and Apollo protects newly replicated telomeres

RAP1 provides a parallel layer of control over the consequences of DNA-PK engagement (Fig. 6C). TRF2-bound RAP1 limits DNA-PK-dependent recruitment of LIG4 and thereby suppresses cNHEJ(38, 59, 65), whereas Apollo-dependent processing generates an overhang that protects newly replicated leading ends from joining. Consistent with these parallel functions, RAP1 loss strongly sensitized cells to disruption of Apollo catalytic activity and its interaction with TRF2. DNA-PK inhibition completely suppressed this synthetic lethality and permitted long-term propagation of Apollo/RAP1 double-knockout cells. Remarkably, these cells maintained stable telomere lengths under DNA-PK inhibition despite lacking canonical Apollo-dependent leading-end processing and RAP1-dependent suppression of cNHEJ. Thus, Apollo-mediated processing is not absolutely required for long-term telomere maintenance when DNA-PK activity is suppressed, further supporting the existence of alternative routes for generating a maintainable and protected chromosome end.

### Regulated chromosome-end processing controls telomere length

Our data show that the consequences of this pathway extend beyond acute end protection to long-term telomere length homeostasis. Endogenous TRF2 F162 mutations caused progressive telomere shortening in telomerase-positive human cells, accompanied by telomere dysfunction, whereas continuous DNA-PK inhibition prevented both phenotypes. Apollo loss produced a similar, although generally slower, shortening phenotype that was likewise suppressed by DNA-PK inhibition. In contrast, extensive disruption of the TRF2 Basic domain or mutation of reported determinants of TRF2-dependent RTEL1 regulation did not reproduce these telomere-length defects under the conditions examined here. Together, these findings identify regulated leading-end processing as a route through which TRF2 controls human telomere length. TRF2 tethers and restrains Apollo, DNA-PK licenses its productive engagement with the chromosome terminus, and RAP1 independently limits the end-joining output of DNA-PK. Disruption of this coordination creates a DNA-PK-dependent state that promotes telomere dysfunction and progressive shortening, whereas inhibition of DNA-PK permits telomere maintenance through pathways that do not require canonical Apollo-dependent processing. This model links chromosome-end processing directly to long-term telomere length homeostasis and places DNA-PK at a central decision point in determining the fate of newly replicated telomeres.

## Material and Methods

### Human Pluripotent Stem Cell Culture

WIBR3 human pluripotent stem cells (hPSCs) (NIH stem cell registry #0079)(67) were maintained on irradiated mouse embryonic fibroblasts (MEFs; 4.1 x 10^5 cells/cm^2) in hPSC medium consisting of DMEM/F12 supplemented with 20% knockout serum replacement, 1x nonessential amino acids, 1 mM glutamine, 1x penicillin/streptomycin, 0.1 mM β-mercaptoethanol, and 4 ng/mL heat-stable basic fibroblast growth factor. Media was changed daily, and cells were passaged weekly using 1 mg/mL collagenase type IV. For essentiality and DMS screening, edited cell pools were cultured under identical conditions but were single-cell-passaged every 7 days in a 1:20 ratio using trypsin with 0.25% EDTA, which was inactivated using 5% fetal bovine serum (FBS) added to the hPSC medium. The day before and the day after passage, the medium was supplemented with 10 µM Rho-associated, coiled-coil containing protein kinase (ROCK) inhibitor (Y27632) to increase cell survival.

### loHAP generation and Clonal hPSC Isolation

TRF2 loHAPs and TRF2/Apollo (TA) loHAPs were generated as described previously(43). Briefly, sgRNAs were chosen based on MIT specificity scores and positioned to delete one full gene copy and upstream regulatory sequence. After nucleofection, cells are seeded onto 96 well plates at 100 1000 cells/well. After 12 days of growth, cells were replica-plated, and the remaining cells were harvested in 2x PCR-compatible lysis buffer (100 mM KCl,4 mM MgCl2, 0.9% NP-40, 0.9% Tween-20, 500 μg/mL proteinase K, in 20 mM Tris at pH 8). The cell lysate was incubated overnight at 50°C and then heated for 10 min at 95°C to inactivate proteinase K. Cell clones were genotyped using Sanger sequencing of a junction-spanning PCR (PCR primers outside of the intended deletion) and NGS of intronic SNPs. Primer sequences are listed in Table S1. All cell lines generated and discussed are listed in Table S6.

### HDR Mutagenesis

Mutagenesis was performed as previously described(43, 44), with minor adjustments. Targeted designer mutations were introduced with pools of 150–200 nt single-stranded oligonucleotide HDR templates centered at the CRISPR/Cas9 cut site. Oligo pools were purchased from Integrated DNA Technologies (IDT). HDR templates were designed with synonymous CRISPR/Cas9 blocking mutations to increase integration efficiency; when synonymous PAM-ablating mutations were not feasible, sgRNA-blocking mutations were introduced proximal to the cut site. All HDR templates contain a ≥2 nucleotide change relative to the wildtype sequence to distinguish designer mutations from sequencing error. Mutagenesis was performed by nucleofection into 1 million loHAP cells using P3 Primary Cell 4D Nucleofector reagents (Lonza). When indicated, cells were nucleofected in the presence of 100 pmol ssDNA oligo pools as HDR donor templates (IDT). To assay for changes in mutation spectra, nucleofected cells that could be interrogated by a single sequencing amplicon were pooled and divided into three independent biological replicates. Each biological replicate was cultured as described above and single-cell-passaged weekly at a ratio of 1:20. Remaining cells were split between two frozen cell stocks and two lysis tubes as described under loHAP generation. Sequencing was performed by PCR amplification using TAKARA GXL polymerase and a cell lysis equivalent of between 10,000-20,000 genomes per technical replicate. Between 4 and 8 technical replicates were performed per biological replicate until the number of unique alleles detected was saturated. Amplicons were i5/i7 barcoded, pooled, purified using SPRI bead purification from the UC Berkeley DNA Sequencing Facility, and run on 150 PE iSEQ for quality control before NovaSeq X deeper sequencing at the Center for Advanced Technology in UCSF. All sequencing primers, sgRNA sequences, and HDR oligo templates are contained in Tables S1-S5.

### Frame-shift Analysis

For single-sgRNA experiments, NGS fastq files were analyzed with CRISPResso2(68) to merge reads, quality filter reads, quantify unique alleles, and quantify in-frame, frameshift allele, and unmodified alleles. *CRISPRessoBatch_quantification_of_frameshift_splicing.txt* outputs from CRISPResso2 run using CRISPRessoBatch mode were visualized into barplots using python library *matplotlib*.

### Translated Allele Classification and Data analysis

For HDR mutagenesis experiments, sequencing reads were processed and classified as previously described(44). Briefly, NGS fastq files were demultiplexed and analyzed using CRISPResso2. Allele frequency tables were processed by a custom Python script to identify and quantify alleles with full HDR (defined by complete integration of the HDR template) or partial HDR (defined by integration of the HDR template to one side of the predicted cut site). Alleles with lesions that did not extend from the sgRNA cut site positions within an amplicon were removed and single nucleotide substitutions not proximal to cut sites that were not generated by HDR were determined to be PCR error and corrected to wildtype. Alleles that were PCR-corrected to wildtype and alleles showing multiple editing events were excluded from the analysis. Remaining alleles were translated, collapsed based on the translated protein changes, and summed across PCR technical replicates for each biological replicate, timepoint, and amplicon. Alleles with week 1 frequency above a given threshold in at least one biological replicate were retained. Alleles were normalized to total read depth and the fold changes were calculated with respect to a timepoint or treatment condition. To calculate log2 fold change of alleles that were completely depleted (and thus had a fold change of 0), 0.001 was added to all fold change values before calculating the log2. Heatmaps, dotplots, and other visualizations were generated using *Matplotlib* and *Seaborn*.

### Mutant clone isolation

Nucleofected cells were seeded onto MEF-coated 96-well plates at 1, 3, 10, 30 or 100 cells/well in hPSC medium supplemented with 10 µM ROCKi (Y27632). On day 12, plates were duplicated to generate gDNA lysis and then NGS genotyped as described above. Wells that only showed one allele (>99% allele frequency) were expanded and genotype-confirmed to establish clonal cultures. A list of all cell lines generated in this study can be found in Table S6.

### Telomere length restriction fragment analysis

Genomic DNA was prepared and processed as previously described(44). Briefly, genomic DNA was digested with MboI, AluI, and RNase A overnight at 37°C. The resulting DNA was normalized, and 2 µg of digested DNA was resolved via gel electrophoresis. Gels were dried under vacuum for 2 hr at 50°C, denatured in 0.5 M NaOH and 1.5 M NaCl for30 min at 25°C with shaking, and neutralized with 1 M Tris (pH 7.0) and 3M NaCl twice for 15 min at 25°C with shaking. Next, the gel was prehybridized in Church’s buffer for 1 hr at 55°C and subject to in-gel hybridization with 32P-radiolabeled [CCCTAA]x4 telomeric. Gels were washed three times for 10 minutes in 4x SSC at room temperature then exposed on a phosphorimager screen. Exposed TRF images were analyzed for telomere length as previously described(44). Line plots of lane intensities were measured from acquired phosphorimager gel Tiff files using Fiji/ImageJ2 - Plot Profile tool for each lane to generate pixel-distance lane intensity profiles. Net intensity profiles for each lane were then calculated by subtracting against the average background lane intensities of two no-sample sections of the gel image. Pixel equivalent DNA ladder migration distances from the well (Quick-Load 1 kb Extend DNA Ladder, NEB) were used to fit a non-linear regression function, log(y)=m·x + b, where x is the pixel distance from the well and y is the DNA MW in (kb) using python library *numpy*. This equation was then used to interpolate MW*_i_* at a given distance *i* from the well in the TRF phosphor image. Telomere length distribution was plotted, and mean telomere length was then calculated by taking the sum of 10 row averages for each Int*_i_* and MW*_i_* according to the formula: Σ(Int*_i_*)/Σ(Int*_i_*/MW*_i_*)(69).

### ATM/DNA-PKi Inhibition

TRF2 loHAP and TRF2 mutant cells were treated with hPSC media supplemented with 50 nM AZD0156 ATMi or unsupplemented control where indicated. TRF2/Apollo (TA) loHAP and TA loHAP derived F162, Apollo, and DKO mutant cells were treated with 1 µM M3814 (Selleck) or NU7026 10 µM (Selleck) as indicated. For drug treated imaging experiments, cells were plated and drug treated as described for 48 hours before fixation and imaging analysis was performed.

### Structural visualization

A python script was used to map log2 fold change in allele frequency onto the PDB file B-factor column for visualization. Protein structures were extracted from the Protein Data Bank (PDB) and models were visualized in ChimeraX(70). PDB IDs are included in the Fig. legends.

### Alkaline phosphatase staining

After media was removed from hPSCs grown on MEFs, the plates were washed once in PBS and then treated with cold 4% PFA for 10 min at room temperature. Cells were then washed twice with PBS, and then equilibrated in 100mM Tris-HCl (pH 9.5) for 10 min at room temperature. 200µL of stock solution (Roche) was added to 10mL of 100 mM Tris-HCl and then added to the cells. Cells were developed in the dark for ∼1hr at room temperature until the desired staining intensity was reached. Cells were washed once more and stored in PBS.

### Crystal violet staining

hPSCs were grown MEF-free on Matrigel (Corning) plated plates for one week in drug or control media. After media was removed from plates, cells were fixed and stained in 0.2% (w/v) crystal violet solution in 20% methanol for 30 mins at room temperature and then washed with water to remove background.

### Immunofluorescence Staining

Cells were plated on Matrigel (Corning) coated Phenoplate-96 imaging plates (Revvity) at a seeding density of 20,000 cells per well 24-48 hours prior to fixation with 4% Paraformaldehyde for 10 minutes at room temperature. Following a wash in 1x PBS, cells were permeabilized in 0.1% Triton X-100 for 15 minutes at room temperature, before an additional wash in 1x PBS and 15 min blocking in Blocking buffer (3% BSA, 5% horse serum, 0.1% Tween-20 in PBS) at room temperature. Primary (anti-TRF1: 1/10,000, anti-TRF2: 1/2,000, anti-γH2AX: 1/2,500, anti-53BP1: 1/2,500) and secondary antibody (Alexa 647-Anti-mouse IgG: 1/5,000, Alexa 488-Anti-rabbit IgG: 1/5,000) staining occurred consecutively at room temperature for 1 hour each. All antibodies were diluted in the blocking buffer as described above. Nuclei were stained with 0.05 µg/mL DAPI (Sigma-Aldrich) in PBS, for 15 minutes at room temperature. Cells were washed three times in 1x PBS with 0.1% Tween-20 after each step of staining: primary, secondary, and DAPI.

For Tel-C fluorescence in-situ hybridization (FISH), blocking buffer was supplemented with RNAseA and cells were immunolabeled as above. Cells were subjected to a second round of fixation with 4% Paraformaldehyde for 10 minutes at room temperature followed by a wash in 1x PBS. Cells were further permeabilized in KCM buffer (120 mM KCI, 20 mM NaCI, 10 mM Tris pH 7.5, 0.1% Triton), dehydrated with a graded series of ice-cold 75%, 85% and 100% ethanol for 2 minutes each, air dried for 30 minutes and hybridized with PNA probes (PNA Bio; TelC-Cy3: 1/2,000) in hybridization buffer (10 mM Tris-HCl, pH 7.5; 0.5% blocking reagent (Roche); 70% formamide) at 85°C for 10 minutes followed by overnight incubation at room temperature. Cells were then washed twice with hybridization wash #1 (10 mM Tris-HCl, pH 7.2; 0.1% BSA; 70% formamide) and three times with hybridization wash #2 (100 mM Tris-HCl, pH 7.2; 150 mM NaCl, 0.08% Tween-20). All immunofluorescent images were captured using the Opera Phenix high-content imager with a 63x water-immersion objective and analysis was done using Harmony software (Revvity) on maximum-projected z-stacks. TIFs and co-localizations were called based on >50% overlap of foci.

## Acknowledgements

We thank the members of the Hockemeyer lab for advice and critical comments on the manuscript. We would also like to thank Alison Bertuch for insightful discussions throughout the project.

## Funding

National Institutes of Health grant 1R01CA307971 (S.H., C.S., R.L., S.T., D.H.)

National Institutes of Health grant R21AG095841-01 (S.H., C.S., R.L., S.T., D.H.)

Innovative Genomics Institute (D.H.)

## Author contributions

Conceptualization: S.H. and D.H.

Methodology: S.H. and D.H.

Investigation: S.H., C.S., R.L., S.T.

Visualization: S.H., A.M., A.J.

Funding acquisition: D.H.

Project administration: S.T.

Supervision: D.H.

Writing – original draft: S.H. and D.H.

Writing – review & editing: S.H., C.S., R.L., S.T., A.M., A.J., D.H.

## Data, code, and materials availability

All data needed to evaluate the conclusions in the paper are present in the paper and/or the Supplementary Materials. All code is available on the Hockemeyer Lab GitHub. All cell lines will be made available upon request using standard institutional MTAs.

## Supplementary Materials

Figs. S1-13 and Fig. legends

Table S1. Primers

Table S2. sgRNA sequences

Table S3. TRF2 DMS oPools

Table S4. TRF2 I121 oPools

Table S5. Apollo HxHxDH oPools

Table S6. Cell Line Details

Data S1. TRF2 DMS Summary

