## Supplemental Figures S1-13 for "DNA-PK activity is a key regulator for TRF2-Apollo mediated telomere length control"

Hosseinzadeh_Fig. S1

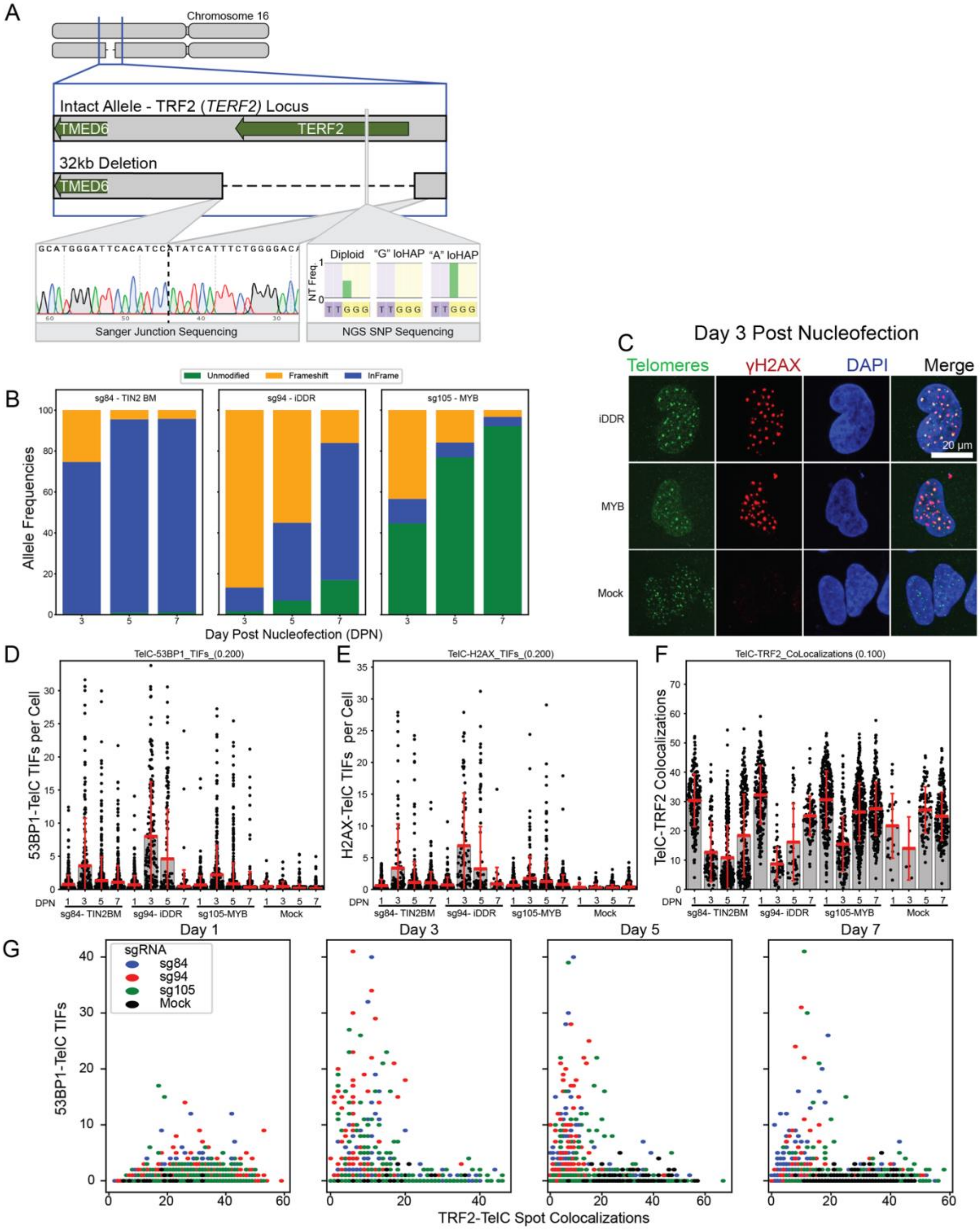



**Fig. S1.**

**(**A) Schematic of TRF2 loHAP generation. Inset panels show sanger sequencing of the junction created by TERF2 allele deletion (left) and next-generation sequencing (NGS) of a single-nucleotide polymorphism on the remaining allele (right). (B) NHEJ screens in TRF2 loHAP over one week of mutagenesis at the TIN2 binding motif (BM, exon 7), iDDR (exon 7), and Myb domain (exon 10). (C) Representative fluorescence microscopy images of edited and mock nucleofected cells at day 3 post nucleofection. Cells were immunolabeled for γH2AX (red) and in situ hybridization of telomeric DNA using TelC PNA probes (green). Scale bar, 10 μm. Quantification of number of 53BP1-TelC TIFs (D), γH2AX-TelC TIFs (E), and TRF2-TelC colocalizations (F) for TRF2 loHAP cells edited with sgRNAs and time matched to allele frequencies shown in (B). Mock nucleofected cells went through nucleofection protocol without any RNP. (G) Correlation between 53BP1-TelC TIFs and TRF2-TelC colocalizations measured in the same cell at each timepoint imaged. Cells are colored by their editing condition.

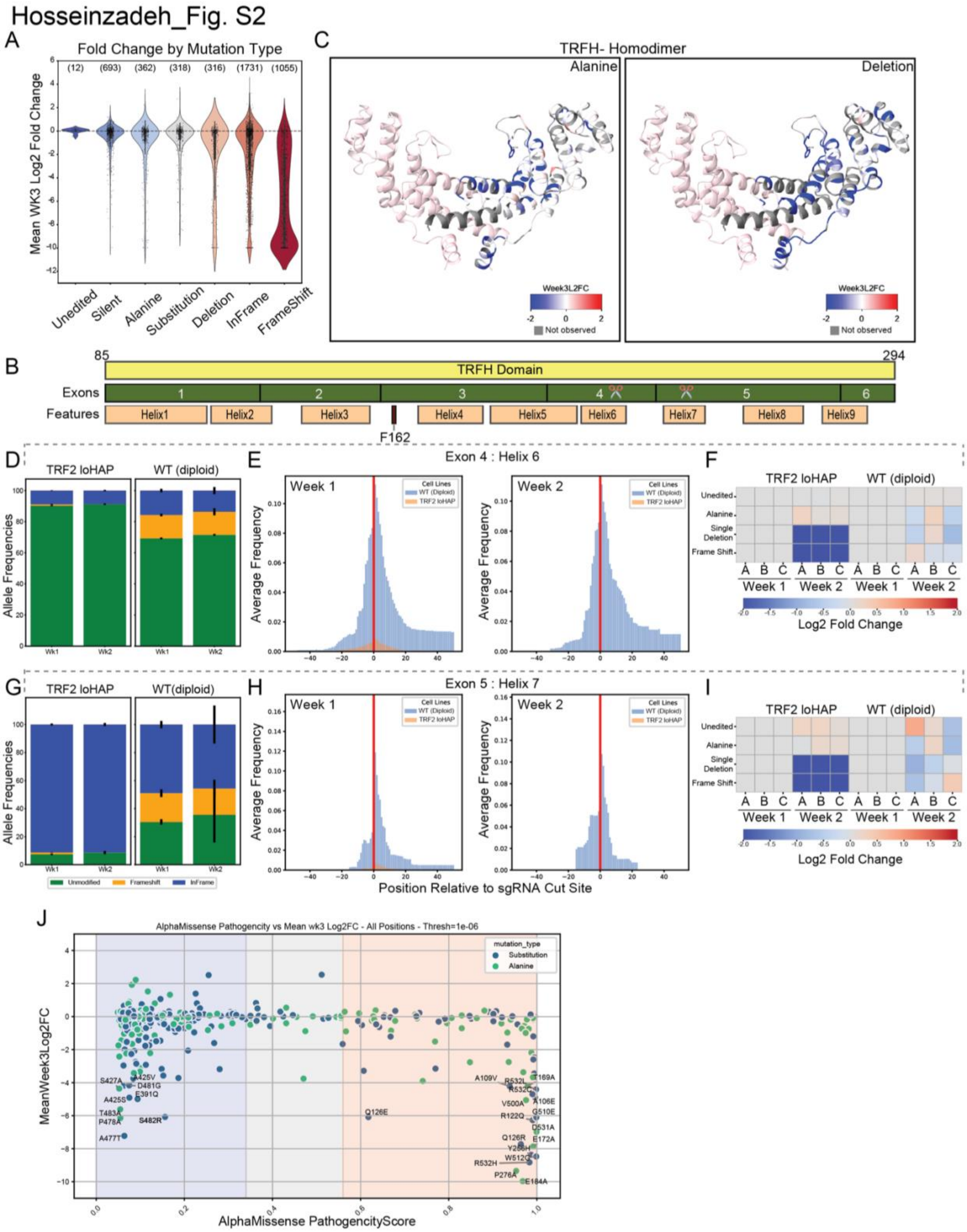


**Fig. S2.**

(A) Mean week 3 log2 fold change in allele frequency of three biological replicates per allele, stratified by mutation type: unedited, silent mutations, alanine substitutions, other substitutions (including clinical variants), precise single-codon deletions, other in-frame NHEJ events, and frame-shift NHEJ events from AA102-542. In parenthesis are the number of alleles observed in each mutation type. (B) Schematic of the TRF2 TRFH domain, TERF2 exons spanning this domain, and positions of the nine TRFH ɑ-helixes and F162 residue. Scissors indicate sgRNA cut sites for data represented in panels (D-F). (C) TRF2 TRFH homodimer with one chain of the dimer colored by the mean week 3 log2 fold change values for alanine substitutions (left) and single deletions (right) for DMS data from Fig. 1E. Model derived from PDB: 3BUA42. Grey values indicate mutations not observed in all three replicates in week 1. Changes in allele frequencies over two weeks of screening (D, G), histogram of the mean per nucleotide deletion frequency, centered on the respective sgRNA cut site at each week (E, H), and heatmaps of log2 fold change for alanine substitutions, single-codon deletions, and frameshift mutations (H, I) for mutational screens in TRF2 loHAP and parental wildtype diploid with sgRNA cut sites of exon 4 and exon 5, as marked in (C). (J) Comparison of mean week 3 log2 fold change in allele frequency of targeted alanine and other substitutions observed at a week 1 frequency ≧1e-06 and the predicted AlphaMissense pathogenicity scores52. Blue, grey, and pink shading indicates thresholds for missense mutation scores being categorized as predicted benign, ambiguous, and predicted pathogenic, respectively.

Hosseinzadeh_Fig. S3

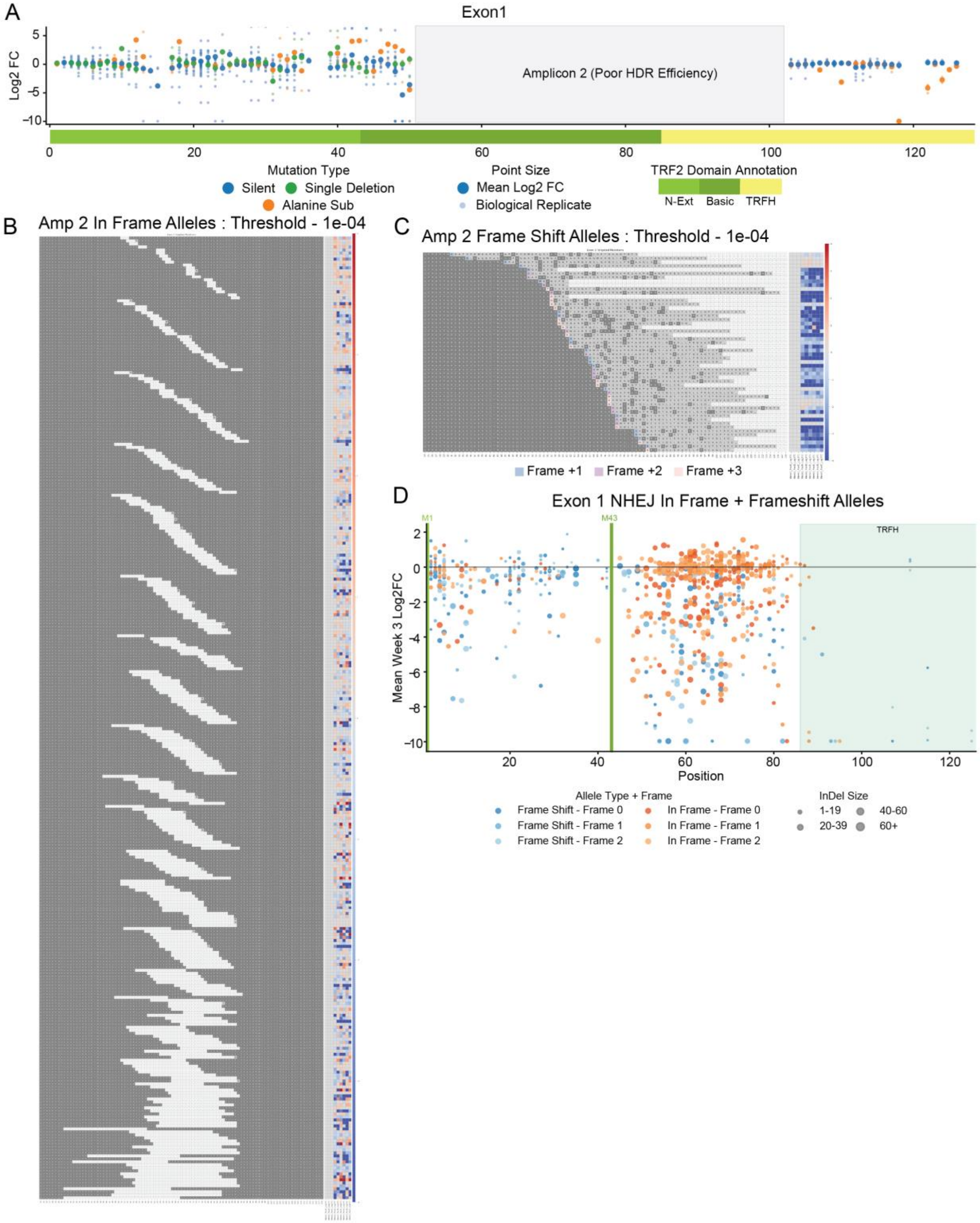


**Fig. S3.**

(A) Summary dotplot of the week 3 log2 fold change for all silent mutations, alanine substitutions, and single-codon deletions generated within the deep mutational scan screen in TRF2 loHAP across all of exon 1. The region with poor HDR efficiency observed in Amplicon 2 (AA51-102) is marked in grey. Heatmaps showing log2 fold change for three biological replicates at each week for in-frame NHEJ (B) and frameshift NHEJ (C) alleles observed in Amplicon 2 at a week 1 frequency ≧1e-04. The first amino acid mismatch for the translated allele is colored by the reading frame of the first nucleotide deleted in the allele. (D) Dotplot of the mean week 3 log2 fold change for all NHEJ alleles observed in exon 1 at a week 1 frequency ≧1e-05. Marked are canonical (M43) and N-terminal extended isoform (M1) translation start sites and the boundary of the TRFH domain. Dots are colored by mutation type and reading frame of the first nucleotide deleted in the allele. Size of the dot corresponds to the range of indel size for the allele.

Hosseinzadeh_Fig. S4

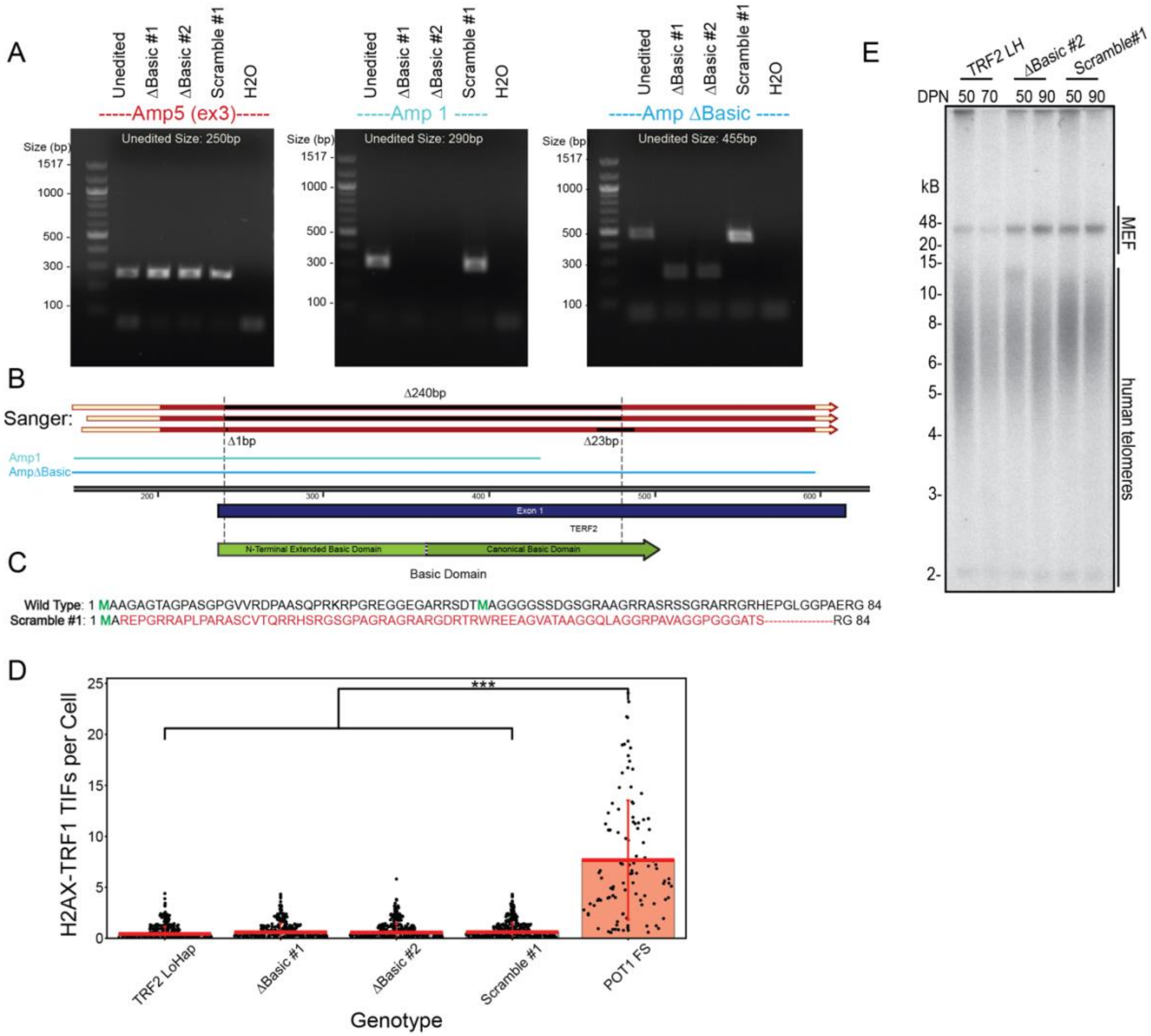


**Fig. S4.**

(A) PCR genotyping of two ΔBasic and 1 Scramble mutants. Amp5 (exon 3) served as an unedited locus control and Amplicon 1 and Amplicon ΔBasic were inside-outside and deletion junction primer sets. (B) Schematic of TERF2 exon 1 and domain map of both Basic domain isoforms. Genotyping amplicons aligned to the unedited sequence are denoted in blue. Sanger sequencing alignments for the three Basic domain mutant clones in (A) are shown in red above, with black indicating deleted sequence in the clones. (C) Wildtype Basic domain sequence aligned to the translated sequence of Scramble #1 Basic domain. (D) Quantification of γH2AX-TRF1 TIFs for unedited TRF2 loHAP and 3 Basic domain mutant clones compared to a TIF+ POT1 frameshift (FS) cell line (red)33. (E) TRF analysis of telomere length after 70-90 days post nucleofection (DPN) for parental TRF2 loHAP (LH) and two Basic domain mutant clones. MEF indicates gDNA carryover from MEFs during hPSC isolation.

Hosseinzadeh_Fig. S5

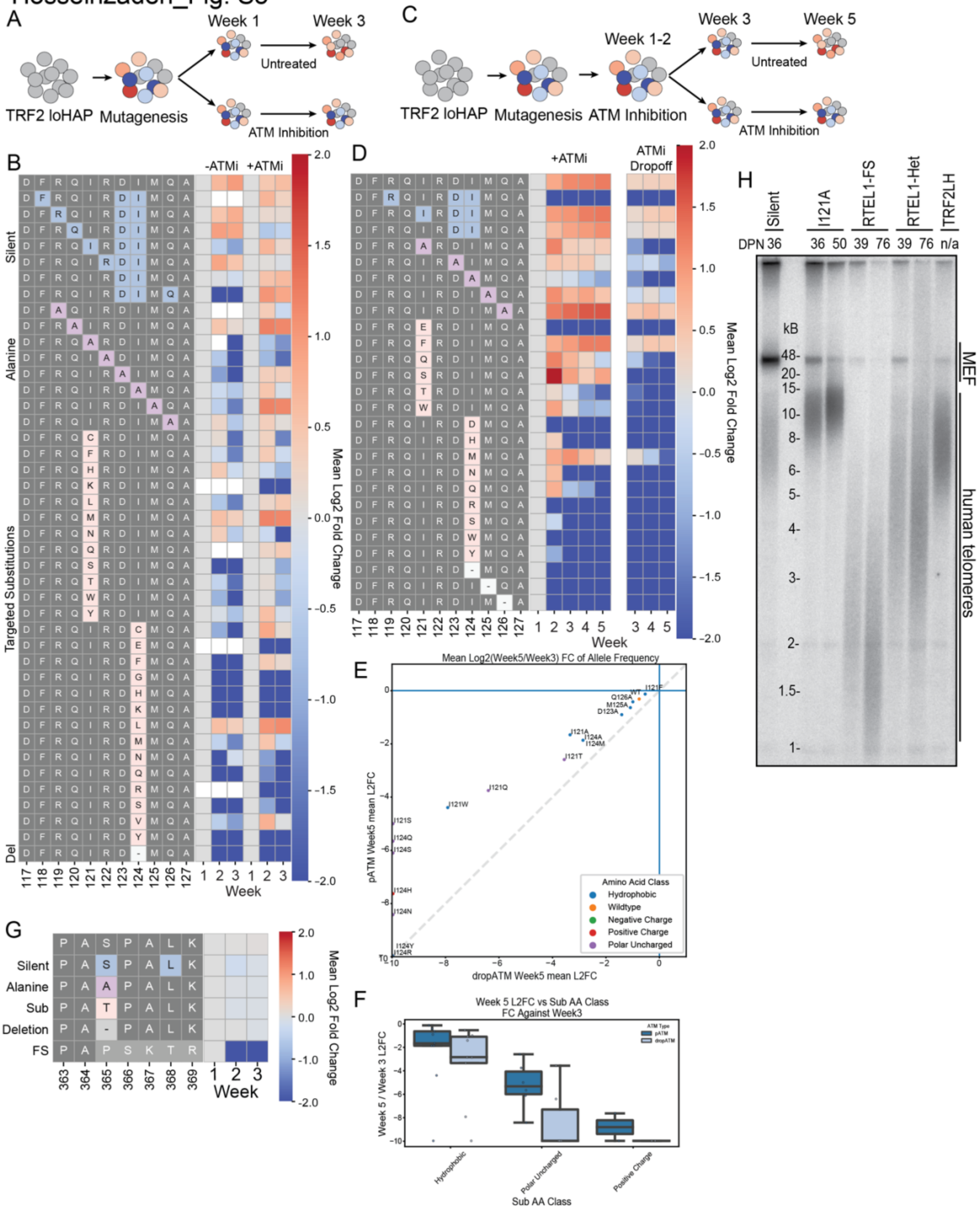


**Fig. S5.**
(A) Schematic of ATM inhibition screen. Edited cells were split immediately following RNP + oPool delivery into +/- ATMi media (AZD0156). (B) Heatmap showing mean log2 fold change of three

biological replicates at each week for indicated targeted HDR mutations around TRF2 I121 (exon 1) across three weeks +/-ATMi. White indicates alleles not observed in week 1 in the -ATMi arm. (C) Schematic of ATM inhibition screen. Edited cells were cultured +ATMi media after editing and split into +/- ATMi at week 3 and selected through week 5. (D) Heatmap showing mean log2 fold change of three biological replicates at each week for indicated targeted HDR mutations around TRF2 I121 (exon 1) across five weeks +/-ATMi, with dropoff as depicted in (C). (E) Comparison of the mean week5/week3 log2 fold change +/-ATMi after dropoff at week 3 for targeted substitutions observed in the I121 DMS in (D). Substitutions are colored by the amino acid class of the missense variant. (F) Data as in (E) stratified by the amino acid class of the missense variant. (G) Heatmap showing mean log2 fold change of three biological replicates at each week for targeted HDR and frameshift (FS) mutations at S365 in the Hinge domain (exon 7) across three weeks. (H) TRF analysis of telomere length after 30-70 days post nucleofection (DPN) for parental TRF2 loHAP (LH), a TRF2 I121 silent clone, a TRF2 I121A clone, and two RTEL1 frameshift (FS) and compound heterozygous (Het) clones. MEF indicates gDNA carryover from MEFs during hPSC isolation.

Hosseinzadeh_Fig. S6

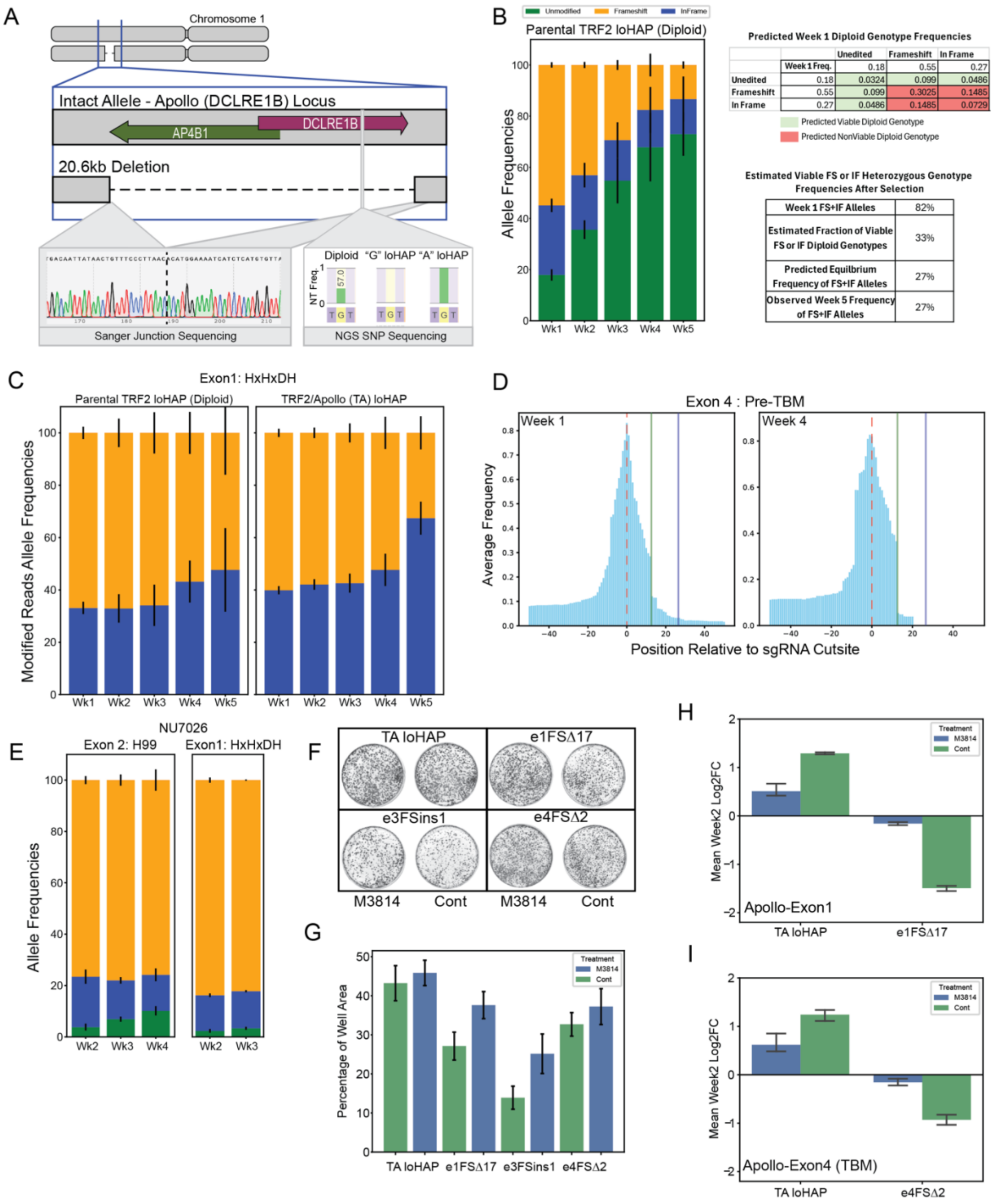



**Predicted Week 1 Diploid Genotype Frequencies**

| | | Unedited | Frameshift | In Frame |
|---|---|---|---|---|
| | **Week 1 Freq.** | 0.18 | 0.55 | 0.27 |
| **Unedited** | 0.18 | 0.0324 | 0.099 | 0.0486 |
| **Frameshift** | 0.55 | 0.099 | 0.3025 | 0.1485 |
| **In Frame** | 0.27 | 0.0486 | 0.1485 | 0.0729 |

Predicted Viable Diploid Genotype

Predicted NonViable Diploid Genotype

**Estimated Viable FS or IF Heterozygous Genotype Frequencies After Selection**

| | |
|---|---|
| **Week 1 FS+IF Alleles** | 82% |
| **Estimated Fraction of Viable FS or IF Diploid Genotypes** | 33% |
| **Predicted Equilbrium Frequency of FS+IF Alleles** | 27% |
| **Observed Week 5 Frequency of FS+IF Alleles** | 27% |



**Fig. S6.**

(A) Schematic of TRF2/Apollo (TA) double loHAP generation. Inset panels show sanger sequencing of the junction created by DCLRE1b allele deletion (left) and next-generation sequencing (NGS) of a single-nucleotide polymorphism on the remaining allele (right). (B) NHEJ essentiality screen in parental diploid TRF2 loHAP at the HxHxDH site (exon 1) of DCLRE1b. Mean of three biological replicates are shown, with error bars representing the standard error of the mean. Frequencies of predicted non-viable diploid genotypes were calculated based on week 1 allele frequencies (right top) to compare the predicted and observed frequency of frameshift and in frame alleles after selection (right bottom). (C) Behavior of modified allele reads for HxHxDH (exon1) screen data in parental TRF2 loHAP and TA double loHAP. (D) Histogram of the mean per nucleotide deletion frequency, centered on the sgRNA cut site at week 1 and 4 for NHEJ screen targeting upstream of the Apollo TBM (exon 4). Green line indicates A501 and purple line indicates Y504, the beginning of the YxLxP motif. (E) NHEJ essentiality screens in TA loHAP in exon 2 and exon 1 from Fig. 2D were split at week 2 into NU7026 (DNA-PK inhibitor) arms. (F) Alkaline phosphatase (AP) staining of TA loHAP and three Apollo frameshift clones. (G) Quantification of the percentage of well area covered by AP stained hPSC cells in (F). Mean week 2 log2 fold change of allele frequency for parental loHAP and Apollo mutant clones after DNA-PKi (M3814) withdrawal for an exon 1 (G) and exon 4 (H) frameshift clone.

### Hosseinzadeh_Fig. S7

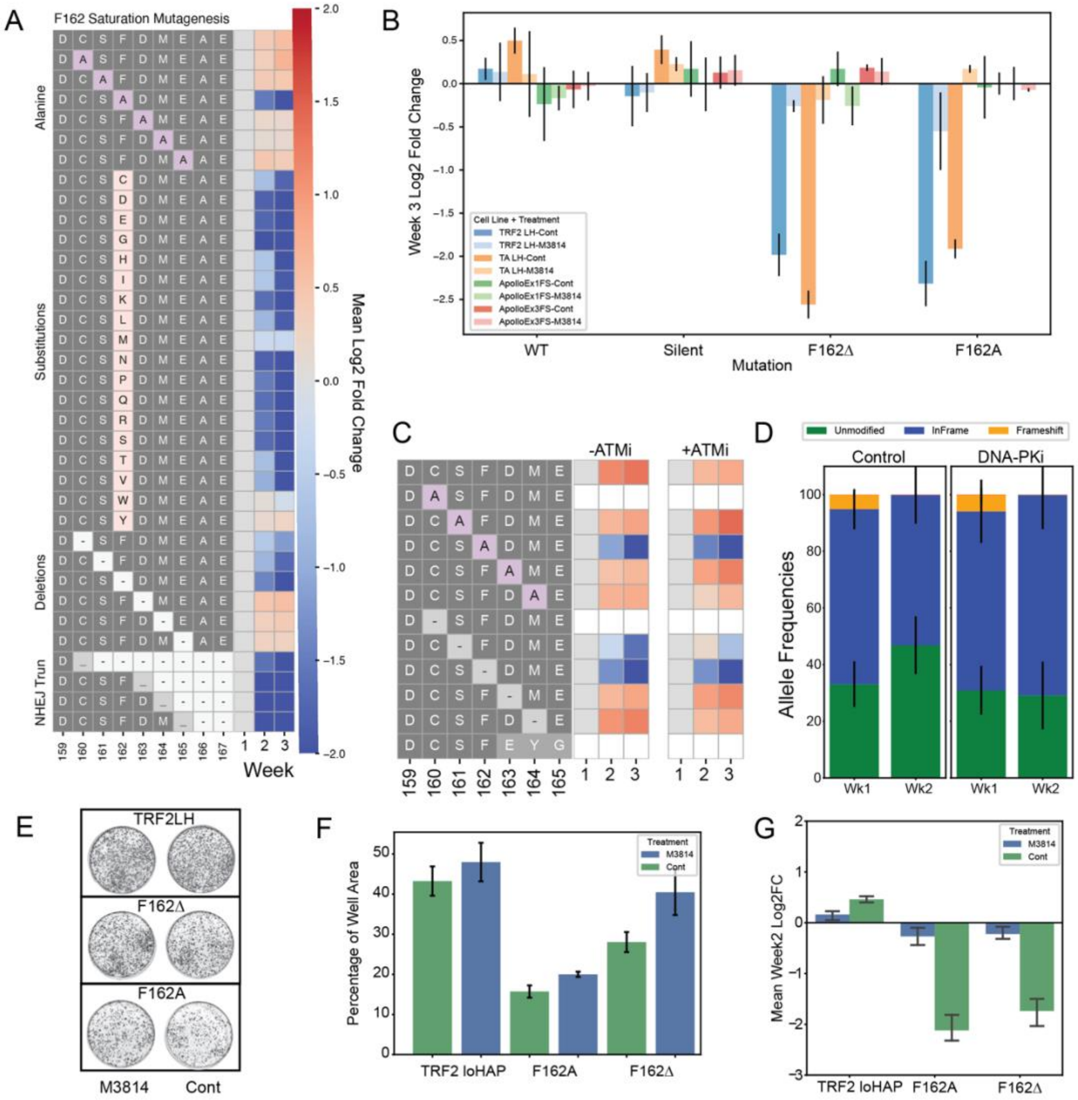


**Fig. S7.**

(A) Heatmap showing mean log2 fold change of three biological replicates at each week for saturation mutagenesis at TRF2 F162 (exon 3) across three weeks. (B) Week 3 log2 fold change of allele frequency for control and F162 mutant alleles observed for each genotype and treatment in Fig. 3B. (C) Heatmap showing mean log2 fold change of three biological replicates at each week for DMS at TRF2 F162 across three weeks +/-ATMi (AZD0156). (D) NHEJ essentiality screens in TA loHAP at F162 +/-DNA-PKi (M3814). (E) Alkaline phosphatase (AP) staining of TA loHAP and two F162 mutant clones. (F) Quantification of the percentage of well area covered by AP stained hPSC cells in (E). (G) Mean week 2 log2 fold change of allele frequency for parental loHAP and F162 mutant clones after DNA-PKi (M3814).

Hosseinzadeh_Fig. S8

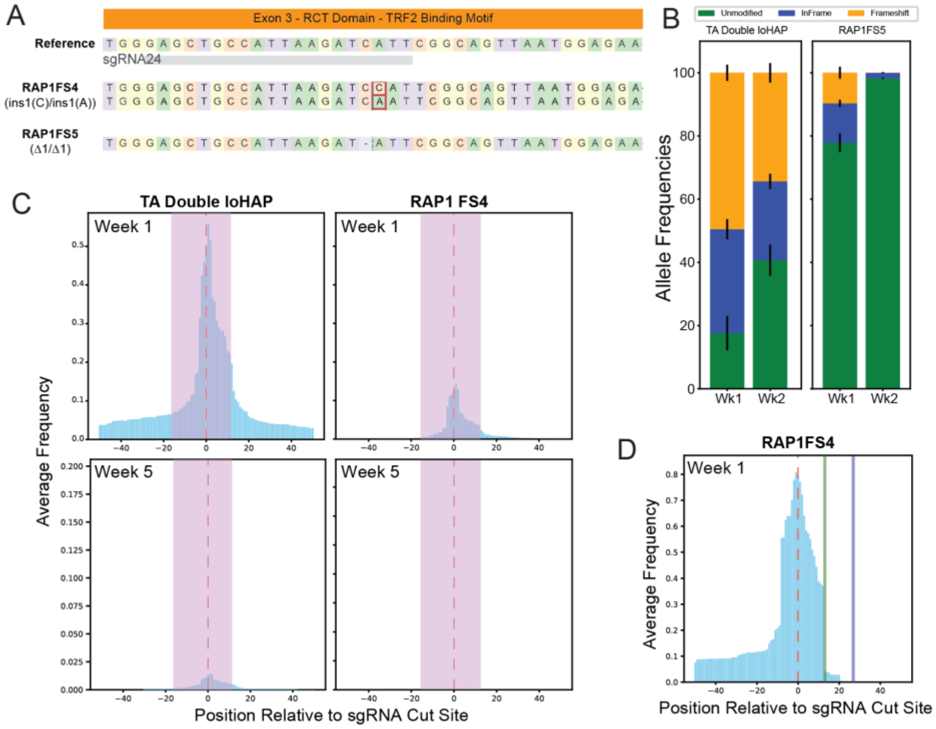


**Fig. S8.**

(A) CRISPResso alignments of NGS genotyping for two RAP1 frameshift (FS) clones generated in the TA loHAP background. sgRNA targeting the TRF2 binding motif in RAP1 exon 3. (B) NHEJ essentiality screen in additional RAP1 frameshift clone at the HxHxDH catalytic site as in Fig.4A compared to parental TA loHAP. Mean of three biological replicates are shown, with error bars representing the standard error of the mean. (C) Histogram of the mean per nucleotide deletion frequency, centered on the sgRNA cut site at week 1 and 5 for NHEJ screen targeting Apollo exon 1 in the TA loHAP and RAP1FS4 lines. Pink indicates the HxHxDH boundaries. (D) Histogram of the mean per nucleotide deletion frequency week 1 NHEJ screen targeting upstream of the Apollo TBM (exon 4) in RAP1FS4 line. Green line indicates A501 and purple line indicates Y504, the beginning of the YxLxP motif.

### Hosseinzadeh_Fig. S9

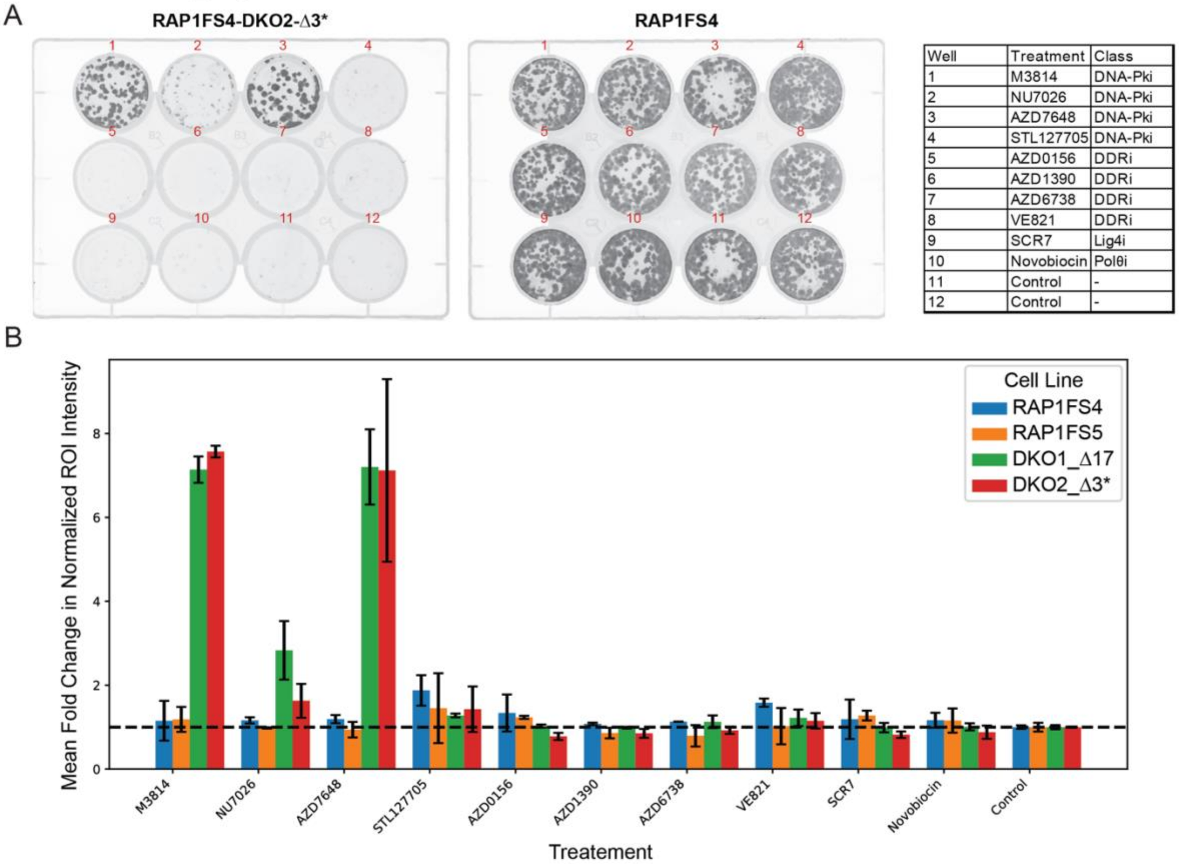


| Well | Treatment | Class |
| --- | --- | --- |
| 1 | M3814 | DNA-Pki |
| 2 | NU7026 | DNA-Pki |
| 3 | AZD7648 | DNA-Pki |
| 4 | STL127705 | DNA-Pki |
| 5 | AZD0156 | DDRi |
| 6 | AZD1390 | DDRi |
| 7 | AZD6738 | DDRi |
| 8 | VE821 | DDRi |
| 9 | SCR7 | Lig4i |
| 10 | Novobiocin | Polθi |
| 11 | Control | - |
| 12 | Control | - |

**Fig. S9.**

(A) Crystal violet staining of a RAP1FS-Apollo double knockout (DKO) clone and parental RAP1FS4 after seven days treatment with DNA repair and DNA damage response inhibitors. Well treatments and drug classes indicated right. (B) Quantification of the mean fold change in the signal intensity (AU) compared to control wells, normalized to the mean fold change for the parental RAP1FS line.

Hosseinzadeh_Fig. S10

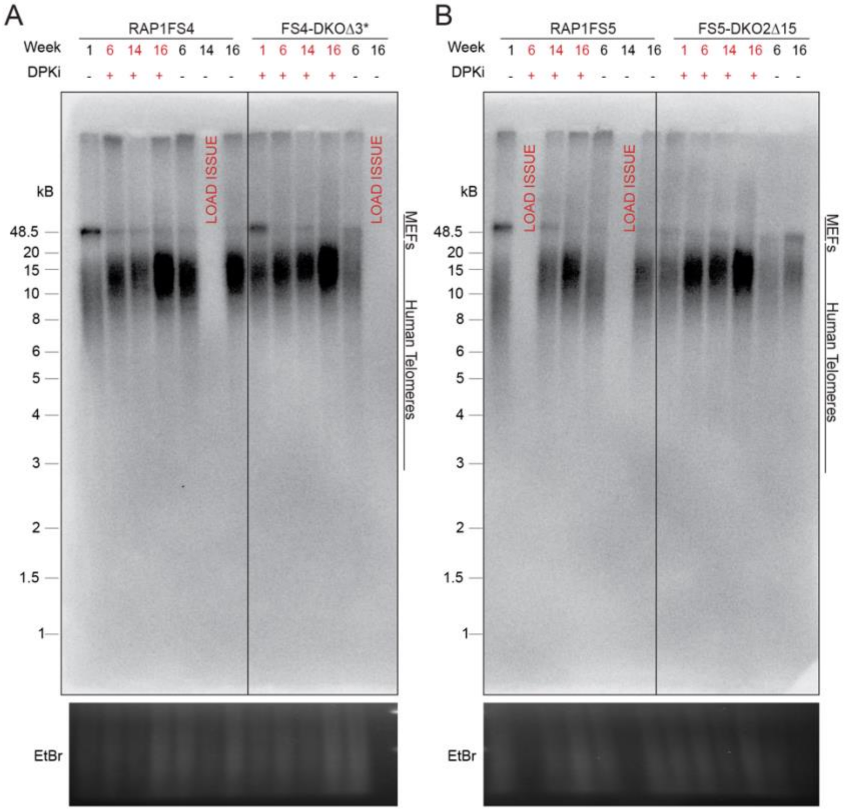


**Fig. S10.**
TRF analysis of telomere length over 16 weeks +/- DNA-PKi treatment in RAP1FS4 (A) and RAP1FS5 (B) clones and daughter RAP1/Apollo DKO clones, all derived in the TA loHAP. DKO cells -DNA-PKi indicate one-week acute inhibitor withdrawal at a given timepoint as DKO cells were not viable without DNA-PKi long term. MEF indicates gDNA carryover from MEFs during hPSC isolation.

Hosseinzadeh_Fig. S11

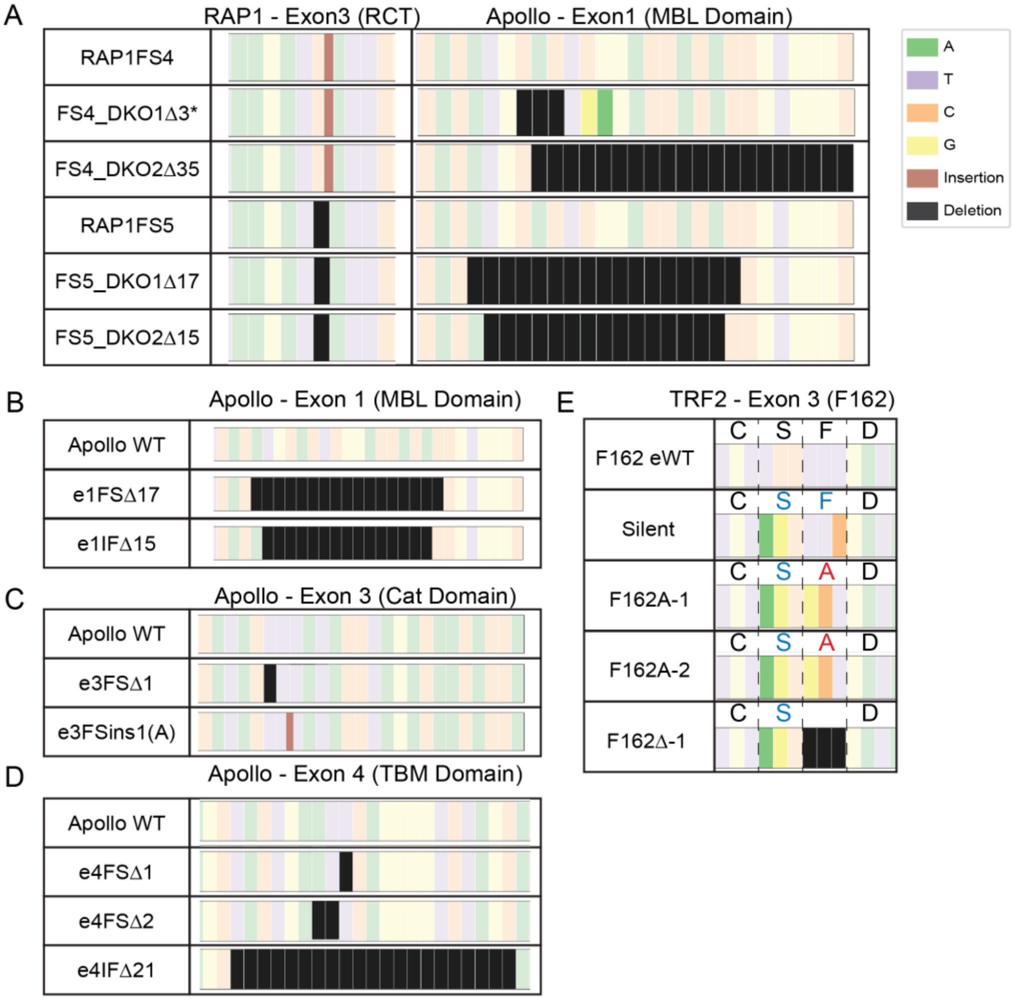


**Fig. S11.**

(A) CRISPResso alignments of NGS genotyping for two RAP1/Apollo DKO clones generated by sgRNA targeting in Apollo exon 1 and their respective parental RAP1FS clones. (B) CRISPResso alignments for two Apollo exon 1 mutant clones (B), two exon 3 mutant clones (C), and three exon 4 mutant clones compared to the parental wildtype. (E) CRISPResso alignments for three F162 mutant clones and control silent F162 mutant and edited wildtype clones. Each set of cell lines were generated in the TA double loHAP background and generated iso-chronically for a given locus in the same round of editing.

Hosseinzadeh_Fig. S12

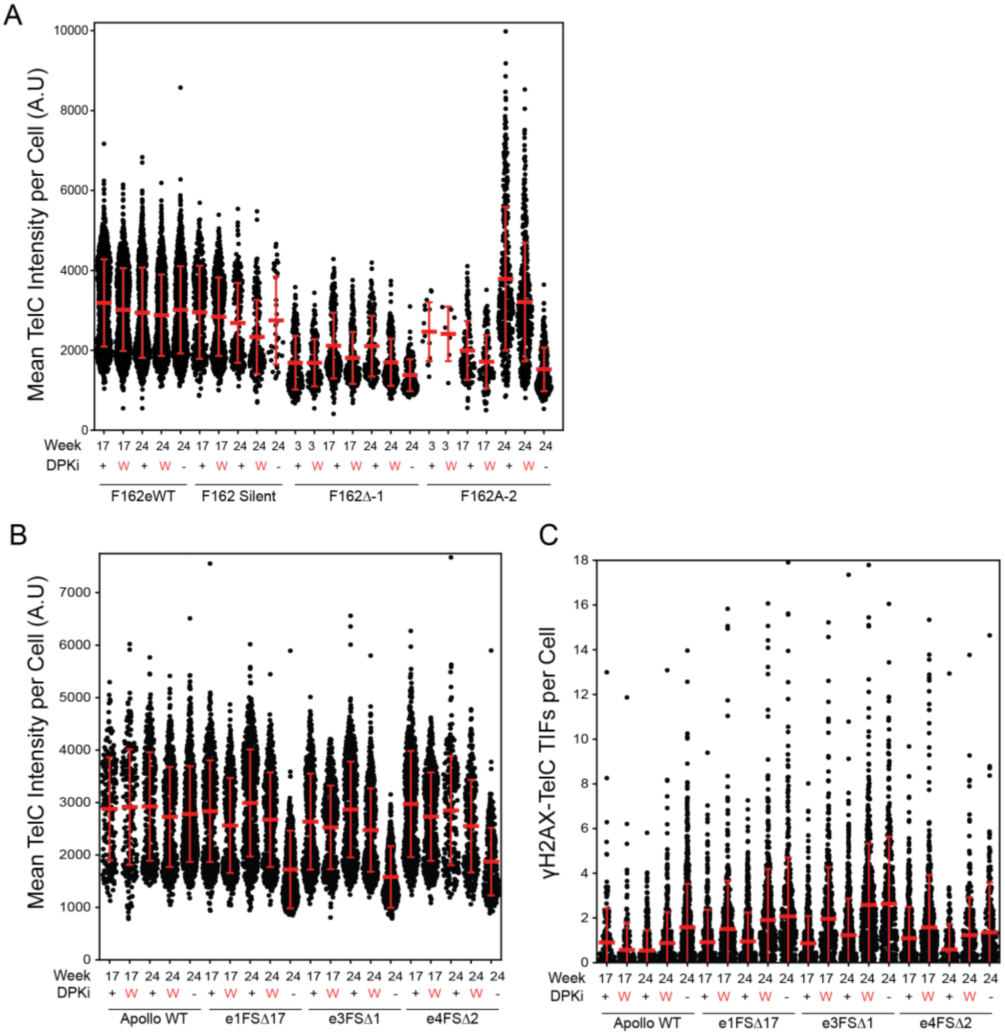


**Fig. S12.**

(A) Quantification of individual telomere foci fluorescence intensity mean fluorescence intensity quantification of TelC foci per nucleus for F162 clones, treatments, and timepoints for cells in Fig. 5A. Quantification of individual telomere foci fluorescence intensity mean fluorescence intensity quantification of TelC foci per nucleus (B) and γH2AX-TelC TIFs (C) for Apollo WT subclone 1, e1FSΔ17, e3FSΔ1 and e4FSΔ2 mutant clones. Week indicates weeks in culture +/-DNA-PKi treatment. W indicates two days of acute withdrawal from DNA-PKi at a given passage.

Hosseinzadeh_Fig. S13

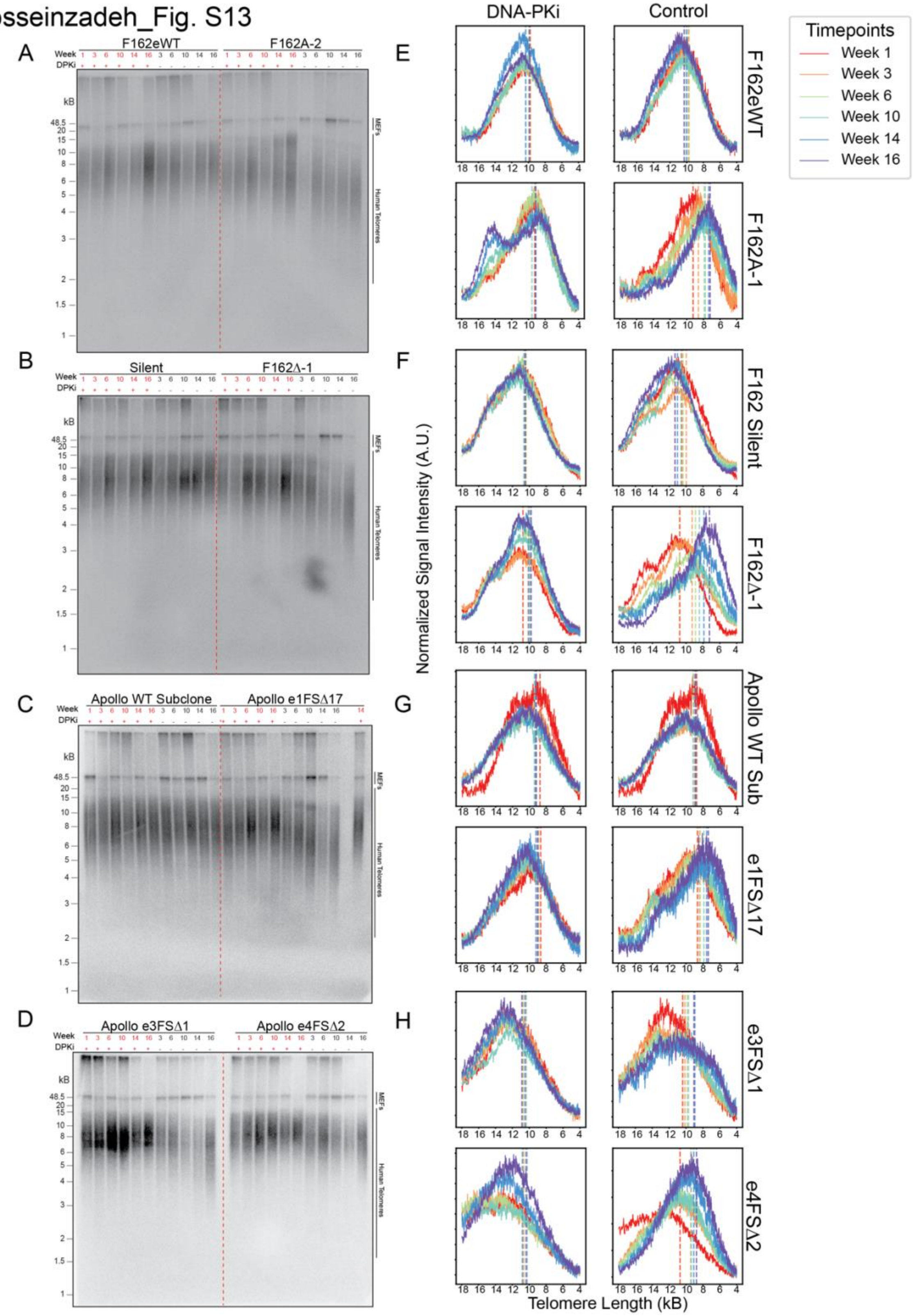


**Fig. S13.**

Granular time course TRF analysis of telomere length over 16 continuous weeks +/-DNA-PKi treatment in F162eWT and F162A-2 (A), F162 Silent and F162Δ-1 (B), Apollo WT subclone 1, and e1FSΔ17 (C), e3FSΔ1 and e4FSΔ2 clones as in Fig. 5F. DPKi = DNA-PKi treatment. (E-H) Normalized TRF signal intensity as a function of size for lanes in (A-D). The dashed line indicates the calculated mean telomere length per week for each genotype and treatment.
